# Generalist viruses with distinct ecological strategies persist in the dynamic subseafloor

**DOI:** 10.64898/2026.12.15.774251

**Authors:** Max Borden, Katherine Opria, Aubrey Tran, Brian Caplan, Troy Osborn, Rika Anderson

## Abstract

Viruses shape microbial communities and global biogeochemical cycles, yet our understanding of viral dynamics comes largely from the sunlit ocean rather than the subsurface biosphere that harbors much of Earth’s microbial life. Here, using a two-year time series of 40 metagenomes from a deep-sea hydrothermal vent, we analyze the temporal dynamics and host range of subsurface virus–host interactions. We identified a small but persistent number of generalist viruses infecting multiple phyla, and in some rare cases, domains. These generalist viruses have distinct ecological strategies compared to specialist viruses: they persist longer, harbor a distinct suite of auxiliary metabolic genes (AMGs), and encode more diverse anti-defense systems than specialist viruses, suggesting that these dense, dynamic habitats select for viral host flexibility. Together, our findings reveal a distinct viral regime in the dark ocean and identify broad host range as a key viral strategy in dynamic subsurface ecosystems.

## Introduction

Viruses are among the most abundant biological entities on the planet ^1^. They kill approximately 20% of microbial biomass daily, reprogram host metabolism, mediate horizontal gene transfer, and shape microbial ecology, evolution, and global biogeochemical cycles ^1–3^. Much of our understanding and conceptual models of viral ecology derive largely from the sunlit ocean ^4–6^, where free-living planktonic hosts and viruses are exposed to predictable seasonal and diurnal cycles. Viruses tune their strategies and exhibit adaptations depending on these conditions ^7–9^.

Yet much of Earth’s prokaryotic biomass resides in the dark ocean and its deep subsurface ^10,11^, where microbes are powered by chemical energy rather than sunlight, the environment is more stochastic, and cells are often aggregated in diverse biofilms attached to particles, rocks, or sediment ^12^. Thus, the features that structure surface viral dynamics are largely absent. We expect subsurface viral dynamics to be more ephemeral and stochastic, and for viruses to adapt to a more host-dense, diverse landscape than predominates in the surface ocean.

Hydrothermal vents, where hot fluid erupts from the seafloor, provide a window into what are likely among the most dense, diverse, and active communities of the marine subsurface ^13,14^. In these systems, seawater percolating through the crust is enriched in hydrogen, methane, sulfides, and metals before emerging at the seafloor ^15,16^, fuelling chemosynthesis and supplying sulfur, iron, hydrogen, and manganese to the global ocean ^17–21^. Vent viruses are abundant and diverse ^22,23^, often integrated as prophage ^24,25^, and frequently encode auxiliary metabolic genes (AMGs) that facilitate biogeochemical transformations ^26,27^. Some initial work from vents has suggested fairly narrow viral host ranges and limited dispersal ^28–30^, but these results come from single time points, since sampling the deep sea is costly and challenging. More recently, work from hydrothermal mats has revealed viruses that span broad microbial taxa, particularly among syntrophic partners ^31^, suggesting that dense mats may select for generalist viruses.

To better examine the lifestyle strategies and dynamics of viruses and their microbial hosts, it is important to track their relationships over time. Time series have been crucial for revealing how microbes and viruses adapt and respond to environmental change ^9,32–36^. A temporal lens is especially valuable for host range, which can determine whether viruses act as highways of gene flow between microbial lineages through cross-infection and horizontal gene transfer. Here, we analyze a two-year time series of 40 metagenomes from a hydrothermal vent at Axial Seamount to characterize the temporal dynamics, host range, and gene content of subsurface viruses. Our results reveal a dynamic and diverse viral community that infects the relatively stable microbial host community with a broader host range than previously appreciated. We identified many generalist viruses that can infect multiple microbial phyla, and these generalist viruses, which appear to be more temporally stable than specialist viruses, exhibit a distinct genomic content and infection strategy compared to their specialist counterparts.

## Results

### Microbial taxonomy, abundance, and function is stable over time in contrast to viral variability

In order to characterize microbial and viral dynamics in the subseafloor near deep sea hydrothermal vents, we analyzed a total of 40 metagenomic samples from a time series spanning two years, with 21 metagenomic samples from 2018 and 19 samples from 2020. Samples were collected from Tiny Towers hydrothermal vent in the International District at Axial Seamount. From these samples, we recovered a total of 562 dereplicated microbial metagenome assembled genomes (MAGs) (**Extended Data Table 1**). First, we characterized the functional repertoire and community composition of the microbial MAGs recovered across the two years. Taxonomic profiling of these MAGs revealed relatively little taxonomic variation at the phylum level across ports and sampling years (**Fig. 1A**). The majority of bins from 2020 were from the Campylobacterota and Pseudomonadota phyla, but those phyla made up a smaller proportion of bins from 2018 (**Fig. 1A**). While the broad phylum-level structure was conserved between ports, a notable increase in the relative abundance of Bacteroidota and Campylobacterota was observed in 2020, suggesting site- and year-specific variation in community composition. Additionally, the archaeal phylum Nanobdellota and bacterial phylum Patescibacteriota–both phyla dominated by organisms with minimal metabolisms and belonging to the DPANN and CPR superphyla, respectively–were among the ten most abundant phyla in both 2018 and 2020. These results corroborate other results indicating relatively high abundances of the DPANN and CPR clades in deep sea hydrothermal vents^37,38^ and oxygen minimum zones (OMZs).^39^

**Figure 1.**
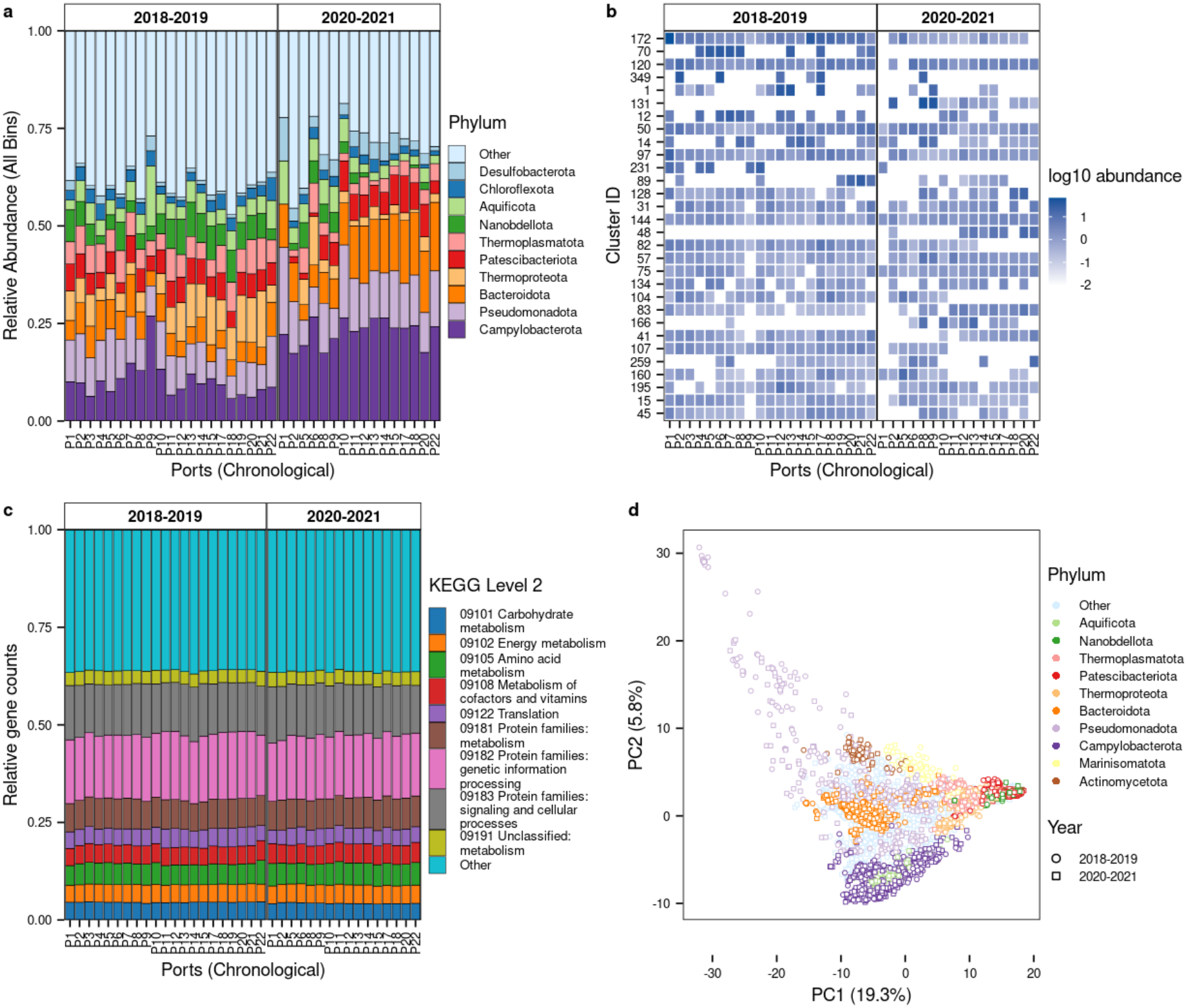
Community structure and metabolic profiling of microbial MAGs over time. **a. Phylum composition across ports.** Relative abundance of the ten most abundant phyla among microbial MAGs recovered at each port in the 2018-2019 (n = 2,271 MAGs) and 2020-2021 (n = 1,649 MAGs) sampling years. Ports are ordered chronologically within each year, indicated by the header above each block. Phyla outside the ten most abundant are pooled and shown in pale blue as “Other” at the top of each bar. **b Microbial MAG abundance heatmap.** Abundance of the 30 most abundant dereplicated microbial MAG clusters across ports. Each row is a MAG cluster and each column a port. Fill intensity in dark blue denotes log10 abundance; white cells indicate the cluster was not detected. Rows are ordered by total abundance summed across all ports, with the most abundant cluster at the top. **c. KEGG metabolic composition of microbial MAGs across ports.** Proportion of genes assigned to each KEGG category 2 at each port. The nine most abundant categories are shown individually and all remaining categories are pooled in cyan as “Other” at the top of each bar. **d**. **Metabolic module ordination.** Principal component analysis of metabolic module completeness across non-dereplicated microbial MAGs (n = 3,920 MAGs), with points coloured by phylum as in **a**. Open circles denote MAGs recovered from 2018-2019 samples and open squares those recovered from 2020-2021 samples. Percentages on each axis give the variance explained by that component. MAGs assigned to phyla outside those shown individually are pooled as “Other”. Values in **a** and **c** are proportions of the totals described above, and values in **b** represent single abundance measurements per port.

To visualize the dynamics of individual microbial lineages over time, we examined the relative abundance of a subset of high coverage MAGs over time (**Fig. 1B**). This analysis revealed both persistent and boom–bust dynamics across MAGs (**Fig. 1B**), in which some microbial lineages show long-term stability across time points and years (e.g. clusters 144, 120, 75, where a “cluster” represents a cluster of dereplicated MAGs), and others exhibit more ephemeral temporal patterns (e.g. clusters 1, 70, 349).

Microbial functional potential was notably consistent over time. KEGG module composition across metagenomic samples was broadly stable across time points and years, with “genetic information and processing” and “signaling and cellular processes” comprising the dominant functional categories (**Fig. 1C**). The relative stability of these functional categories compared to the instability of taxonomic composition over 2018 and 2020 is consistent with previous reports of functional redundancy correlating with ecological stability.^40–42^ A PCA of KEGG module pathwise completeness scores across all MAGs revealed clustering by taxonomy (**Fig. 1D**), indicating that taxonomy is a stronger predictor of functional repertoire than temporal sampling in these communities. Furthermore, the archaeal Nanobdellota and bacterial Patescibacteriota phyla clustered together along PC1 and PC2. This correlation is expected, as both phyla share well-documented reductions in genome size and metabolic capacity ^43^.

To examine virus dynamics in contrast to that of their microbial hosts, we performed a corresponding set of analyses on the recovered viral populations from 2018 and 2020. We identified viral contigs in the metagenomes and binned them into 3,160 dereplicated viral MAGs (vMAGs, **Extended Data Table 2**), then tracked the abundance of those vMAGs over time. Taxonomically, the viral population in these two years was dominated by *Uroviricota* viruses (**Fig. 2A**). Uroviricota belongs to the dsDNA virus class *Caudoviricetes*, the most abundant and functionally diverse class of viruses on the planet, known to infect bacterial lineages spanning the tree of life.^44^ Viruses from the *Hofneiviricota*, belonging to the ssDNA class Faserviricetes, comprised 0.08% of the population overall and *Taleaviricota*, archaeal filamentous viruses of the recently discovered realm Adnaviria^45^, comprised 0.5% of the population. A large proportion of these deep sea hydrothermal viruses remain unclassified (34.7%). In contrast to the functional stability of the microbial MAGs over time, the viral AMG composition showed substantial temporal variation (**Fig. 2C**). Viral MAGs were less stable in abundance across ports and years compared to microbial MAGs, primarily exhibiting boom and bust dynamics, and thus exhibited a greater degree of temporal variability than has been observed in the surface ocean ^9^ (**Fig. 2B and 2D**).

**Figure 2.**
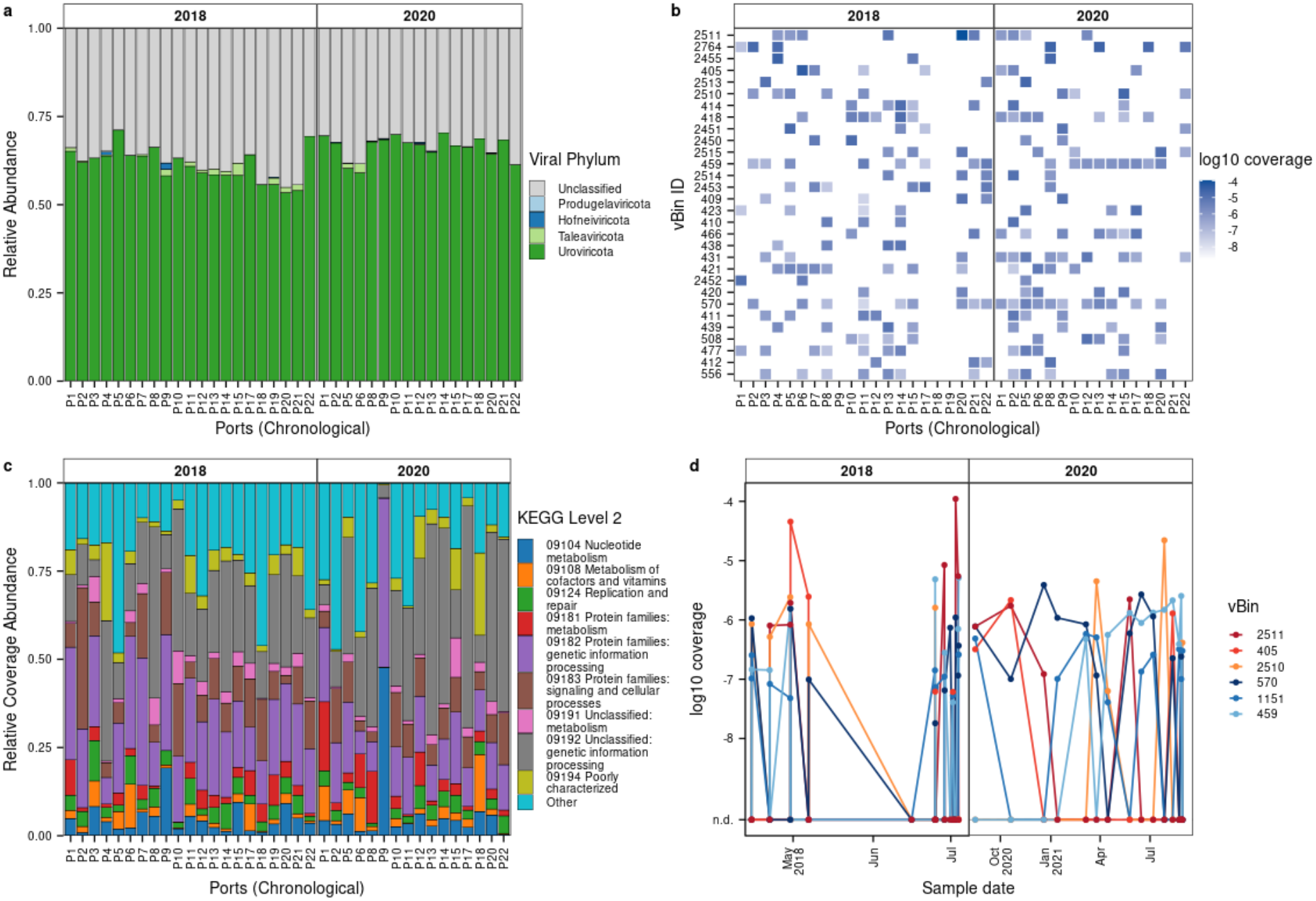
Viral community composition, dynamics and auxiliary metabolic gene content. **A Viral phylum composition across ports.** Relative abundance of viral phyla among contigs classified as viral at each sampling port in 2018-2019 and 2020-2021. Ports are ordered chronologically within each year, indicated by the header above each block. Contigs without a phylum assignment are shown in light grey as “Unclassified”. **b**. **vMAG coverage heatmap**. Coverage of the 30 most abundant dereplicated viral MAGs (vMAGs) across the same ports. Each row is a vMAG and each column a port. Fill intensity in dark blue denotes log10 coverage; white cells indicate the vMAG was not detected. Rows are ordered by total coverage summed across all ports, with the most abundant vMAG at the top. **c**. **Viral AMG composition across ports.** Coverage-weighted proportion of viral auxiliary metabolic genes assigned to each KEGG level 2 category at each port. The nine most abundant categories are shown individually and all remaining categories are pooled as “Other” in cyan at the top of each bar. **d**. **Representative vMAG dynamics.** Coverage over calendar time for six high-coverage vMAGs, selected to illustrate the range of temporal patterns observed. Points falling on the dashed grey line labelled “n.d.” indicate the vMAG was not detected at that port. Values in **a** and **c** are proportions of the totals described above, and in **b** and **d** are single coverage measurements per port. No replicate means, error bars or statistical tests apply to these panels.

### Virus-host interaction networks reveal viruses with both broad and narrow host ranges

To identify putative virus-host interactions within these vent environments, we used two distinct approaches: predictions with the iPHoP pipeline (**Fig. 3A**) and BLASTn searches between viral contigs and CRISPR spacers extracted from host MAGs (see Methods). Our iPHoP workflow predicted a greater proportion of multi-phylum viruses than our CRISPR-based search (**Supplementary Fig. 1A**). Standard CRISPR-based searches naturally underrepresent viral interactions with microbes devoid of CRISPR loci^46^, or viruses harboring counter-defense mechanisms that shut down CRISPR machinery or prevent spacer acquisition ^47^. Analysis of the full iPHoP dataset confirmed this bias: 58% of iPHoP-exclusive interactions involved CRISPR-spacer-lacking hosts, and virus-host interactions identified with iPHoP included viruses with an expanded and more diverse counter-defense arsenal (**Supplementary Fig. 2**). Nonetheless, to maintain stringency, we filtered the virus-host interaction network to include only iPHoP interactions cross-validated by our CRISPR-based BLASTn searches (**Fig. 3B**). In subsequent analyses, we used the full iPHoP network to identify broad trends, and the more stringent cross-validated infection network for specific case studies.

**Figure 3.**
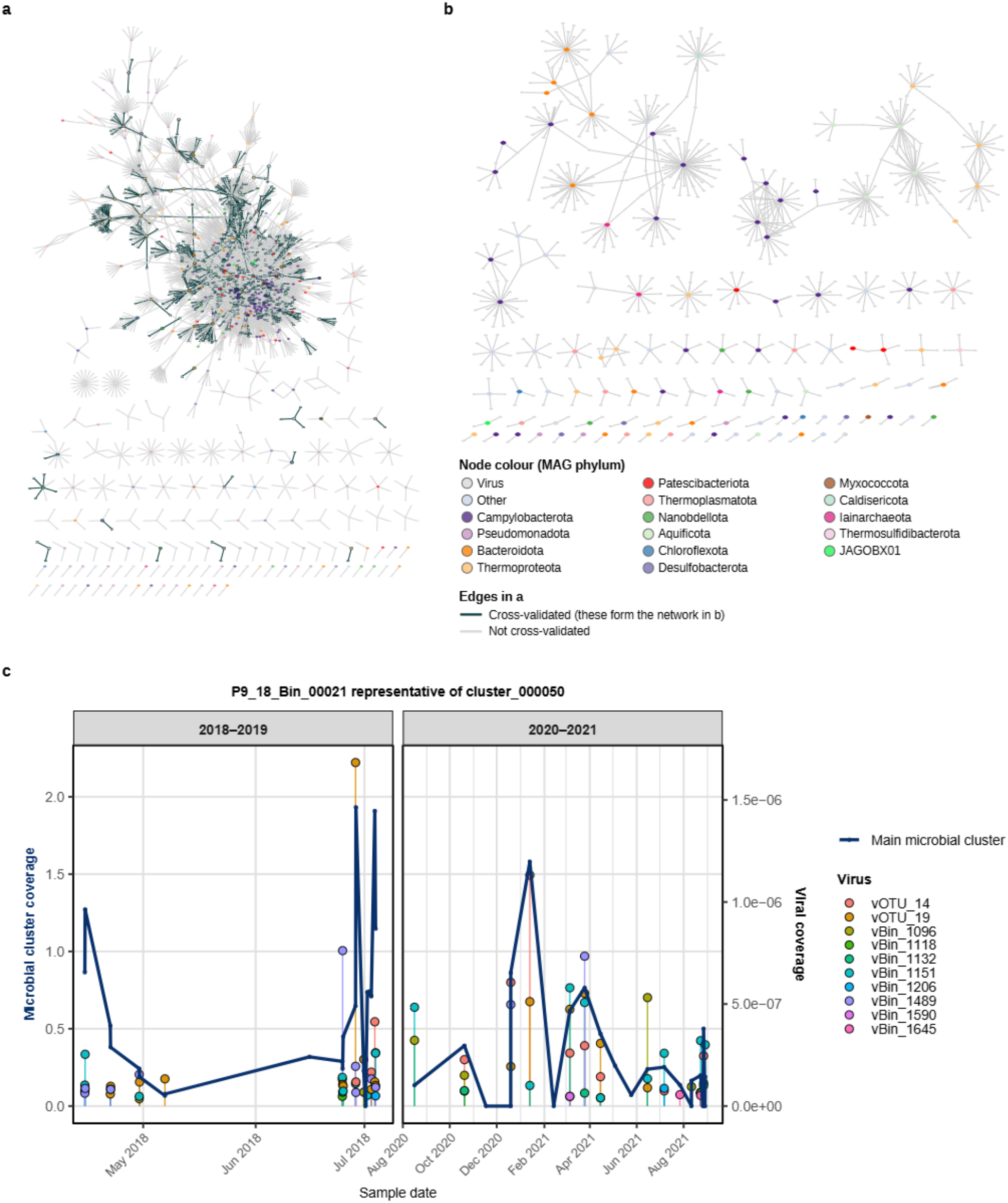
Virus-host interaction network for deep-sea hydrothermal vent microbial communities. **a. Filtered iPHoP network** (see Methods) with edges validated through CRISPR BLASTn matching shown in bold. Nodes represent dereplicated and quality-checked viral MAGS (vMAGs) or viral operational taxonomic units (vOTUs) and their predicted microbial hosts. Microbial host nodes are colored by phylum. Viral MAGs were identified with vRhyme, and unbinned contigs were dereplicated into vOTUs. Host MAGs were dereplicated into 562 clusters using a 96% average nucleotide identity threshold, with cluster representatives shown. **b. Cross-validated infection network** showing only the virus-host interactions validated by both iPHoP and CRISPR BLASTn matching. Edge weight is proportional to the number of supporting CRISPR spacers. Both networks were visualized in Cytoscape. **c.Virus-host temporal infection dynamics**, focusing only on one of the virus-host pairs most highly correlated based on coverage over time.

In order to examine how the relative abundances of viruses and their microbial hosts changed over time, we tested co-abundance correlations for all virus-host pairs. Testing individual virus-host pairs one at a time gave no significant results because most pairs co-occur in only three or four samples, resulting in too few data points for significance testing. So we instead examined whether the total viral pressure on a microbial host tracks host abundance: in other words, for each microbial host, we added together the coverage of every virus predicted to infect it within each sample, then correlated that total viral coverage against the host’s own coverage. Across the 25 microbial hosts whose aggregate viral load was measurable in at least three sampling events, 17 showed positive correlations, though none reached significance individually. The distribution of correlation coefficients was nonetheless shifted above zero (median rho = 0.33, one-sample Wilcoxon signed-rank p = 0.006; **Supplementary Fig. 3A**). Coverage values were normalized for sequencing depth across all samples. In order to ensure that hosts and viruses do not appear to track each other simply because some sampling points had a higher number of viruses or virus-host interactions, we randomly reassigned which viruses infect which hosts and recomputed the whole analysis 1000 times. The correlations from these scrambled networks centered on zero, and the real network fell outside their range (permutation p = 0.002; **Supplementary Fig. 3C**). Therefore, the abundance correlations we observed reflect true biological trends and were not artifacts of sampling. The same pattern held for the broader iPHoP network **(Fig. 3A)**, where predictions identified by CRISPR spacer matches within the iPHoP pipeline showed a comparable shift across 31 host clusters (mean rho = 0.35, permutation p = 0.001; **Supplementary Fig. 4A,B**). This community-wide pattern validated by both the cross-validated and broader networks **(Fig. 3A**, **3B)** supports the hypothesis that host clusters and their identified viruses track each other in abundance. While there were no significant correlations in abundance for individual host-virus clusters, we used the screen to identify case studies for visualization (red dots, **Supplementary Fig. 3B**). **Fig. 3C** depicts abundance over time for cluster_000050 from the validated virus-host network (**Fig. 3B**), which consists of dereplicated MAG P9_18_Bin_00021 and its associated viruses. This was one of the two most strongly correlated virus-host clusters from our network and the best-sampled among them, and demonstrates that viral abundance generally tracked microbial host abundance, but only when examining total viral pressure rather than individual viruses (**Fig. 3C**).

We observed a notably high number of viruses– hereafter referred to as “generalist” viruses– infecting microbial hosts across different phyla. Within our broader iPHoP network (**Fig. 3A**), we identified 3,415 unique vMAGs/vOTUs, 1,463 of which infected multiple microbial MAGs (42.8%), and 662 (19.4%) vMAGs infected two or more distinct microbial phyla. Notably, 191 of these multi-phylum viruses (28.9%) targeted microbial hosts from the CPR/DPANN clades. While viruses exclusive to CPR or DPANN epibionts have been previously established ^48–50^, our network reveals viruses that cross-infect DPANN archaea along with other phyla and domains, including with CPR bacteria, which had only previously been observed in groundwater ^43^. These cross-infections are unlikely to be a byproduct of horizontal gene transfer of CRISPR arrays: within our cross-validated network (**Fig. 3B**), 98.1% of cross-phylum host pairs (53/54) targeted by the same virus encoded completely distinct CRISPR spacers (**Extended Data Table 3**). Previous research has suggested that these epibionts act as “viral bait” for their hosts, and that symbiotic partners may protect DPANN/CPR symbionts by suppressing viral replication ^43,50^. Our results indicate that these CPR/DPANN microbes most commonly shared a virus with microbes from the phyla Campylobacterota and JAGOBX01 (**Fig. 3A; Supplementary Fig. 5**). Campylobacterota are known to be common in hydrothermal systems; JAGOBX01 has only rarely been detected in metagenomics studies ^51,52^, so its ecological role is poorly understood.

### Generalist viruses have distinct temporal dynamics

Viruses infecting multiple microbial hosts were quite common in our infection networks: we observed a total of 1,463 vMAGs/vOTUs with greater than one microbial host in our broader iPHoP infection network, sampled over 40 different timepoints over 2 years (2018-2020). Within our cross-validated infection network **(Fig. 3B),** we observed a relatively smaller proportion of viruses infecting multiple phyla compared to the broader iPHoP network. Most viral lineages in this cross-validated dataset were linked to a single host genus, and viruses infecting multiple hosts across broader taxonomic categories were even more rare (**Supplementary 1B**). Nevertheless, we identified a persistent subset of viral lineages associated with hosts spanning multiple phyla and, in rare instances, domain-crossing interactions in which a virus infected lineages in both the bacteria and archaea (**Fig. 3B**). Because most viral lineages in these systems do not persist continuously across the time series (**Fig. 2B**), our results show that static single-timepoint sampling provides an incomplete record of host range in a fluctuating community. Broadening the observation window across multiple timepoints increases the likelihood of capturing host-switching events, revealing generalist lineages that would otherwise go undetected in single snapshots.

**Fig. 4AB** illustrates a clear example of a generalist virus infecting multiple phyla over time. Here, we visualize the abundance of microbes and viruses within a single cluster (cluster_000092) from our cross-validated infection network, which is one of the two clusters showing the strongest positive correlation between aggregate viral load and host abundance identified in our cross-validated network (**Fig. 3B, Supplementary Fig. 3B**). In this cluster, the abundance of the microbial host identified via both iPHoP and CRISPR matches (P3_18_Bin_00049) dropped to near zero in late 2020 (**Fig. 4A**). Yet, despite this host population crash, associated viral lineages displayed prominent spikes in abundance during that time period. Further investigation of the data revealed that other putative microbial hosts of these viruses (identified via iPHoP, depicted in grey lines in **Fig. 4B**) increased in abundance during these time periods. These abundance dynamics between viruses and their hosts suggest that generalist viral lineages sustain their populations through alternative host reservoirs.

**Figure 4.**
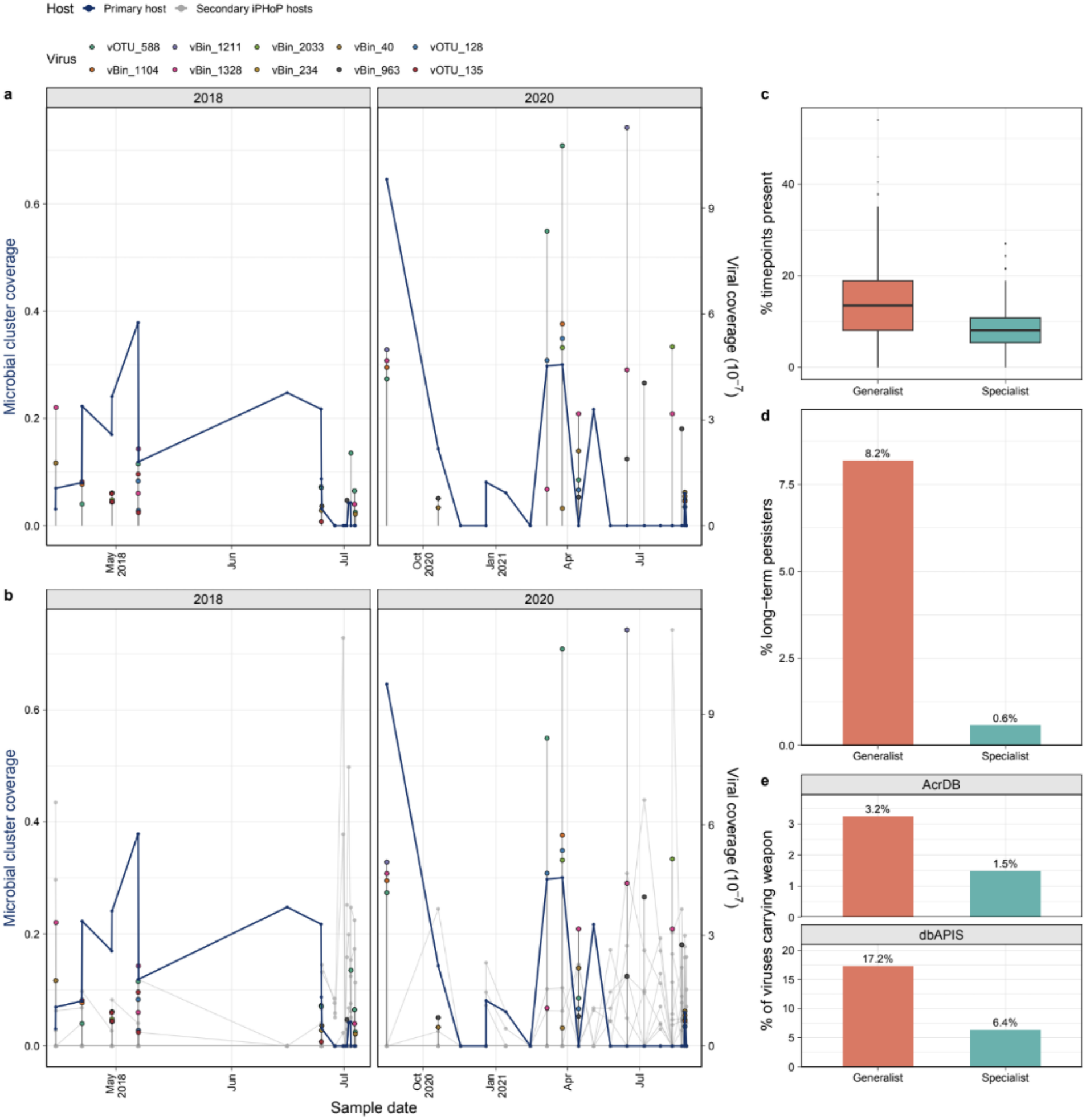
Generalist viruses exhibit host-switching, prolonged persistence and expanded counter-defence arsenals. **a**. Abundance of microbial MAG clusters (navy line with filled circles) and the ten most strongly correlated viral lineages (colored stems with filled circles) across the 2018-2019 and 2020-2021 sampling years. When viral contigs were not included in a vMAG, they were sorted into a vOTU. Left axis, microbial MAG cluster coverage; right axis, viral coverage. Viral stems are shown only where coverage was above zero. **b**. As in **a**, with secondary additional microbial host clusters predicted for the same viral lineages using iPHoP only overlaid (grey lines with small grey circles), showing that viral abundance peaks in late 2020 coincide with blooms of these additional microbial secondary hosts. **c**. Occupancy (the percentage of timepoints at which a virus was detected) for generalist (orange boxes) and specialist (teal boxes) viruses. Center line, median; box, interquartile range; whiskers, 1.5× the interquartile range; points beyond the whiskers are individual viruses. Median occupancy was 13.5% for generalists versus 8.1% for specialists (Wilcoxon rank-sum, P = 1.8 × 10⁻⁵²). **d**. Percentage of viruses classified as long-term persisters (≥25% timepoint occupancy). 8.2% (38 of 464) of generalist viruses were classified as long-term persisters versus 0.6% (5 of 879) of specialist viruses (odds ratio 15.6, 95% confidence interval 6.1–51.0; Fisher’s exact test, P = 2.9 × 10⁻¹³). **e**. Percentage of viruses carrying broad-spectrum counter-defense systems (dbAPIS, lower) or experimentally verified anti-CRISPR proteins (AcrDB, upper). Generalists carried dbAPIS systems more often than specialists (17.2%, 80 of 464, versus 6.4%, 56 of 879; odds ratio 3.1, 95% confidence interval 2.1–4.5; P = 1.4 × 10⁻⁹), with a weaker difference in AcrDB carriage (3.2%, 15 of 464, versus 1.5%, 13 of 879; odds ratio 2.2, 95% confidence interval 0.98–5.1; P = 0.043). Throughout **c**–**e**, n = 464 generalists and n = 879 specialists; P values are two-sided and adjusted across the four comparisons by the Benjamini-Hochberg procedure, as done in a comparable time series analysis by Fang et al. (2024).^1^

This dynamic host-switching ability directly improves long-term survival within the ecosystem. To determine whether generalist viruses outlast specialists, we tracked how often each vMAG appeared across our 2018–2020 time series. Generalists were significantly more persistent, reaching a median timepoint occupancy of 13.5% (n = 464) compared to just 8.1% for specialists (n = 879), a 67% increase (Wilcoxon rank-sum test, P = 1.8×10^-52^; **Fig. 4C**). Furthermore, generalist viral lineages were over 14 times more likely to qualify as long-term persisters (appearing in >25% of timepoints) than the specialists (8.2% vs. 0.6%; odds ratio 15.6, 95% CI 6.1–51.0; Fisher’s exact test, P = 2.9×10^-13^; **Fig. 4D**). Because for this analysis we defined a “generalist” virus as infecting more than one phylum, we also examined the number of phyla infected by a given virus as a continuous variable to determine if that correlated with temporal persistence. The number of predicted host phyla per virus correlated positively with timepoint occupancy (Spearman ρ = 0.44, P = 8.2 × 10⁻⁶⁴, Benjamini–Hochberg adjusted), indicating that temporal persistence increases as the number of host phyla increases.

### Generalist viruses encode more diverse counter-defense systems

To understand the molecular mechanisms enabling generalist viral lineages to overcome diverse immune barriers across multiple hosts, we evaluated the prevalence of viral counter-defence systems across viral lineages **(Fig. 4E)**. Generalist viruses were significantly enriched in broad-spectrum anti-defense systems (as identified by the dbAPIS database) relative to specialists (17.2%, 80 of 464, versus 6.4%, 56 of 879; odds ratio 3.1, 95% CI 2.1–4.5; P = 1.4 × 10⁻⁹; **Fig. 4E**, lower). A similar but weaker enrichment was observed for experimentally verified anti-CRISPR proteins (AcrDB; 3.2%, 15 of 464, versus 1.5%, 13 of 879; odds ratio 2.2, 95% CI 0.98–5.1; P = 0.043; **Fig. 4E**, upper). While significant, the AcrDB comparison is hindered by the smaller size of the experimentally verified Acr reference set compared to the APIS database. Together, longitudinal trajectories consistent with host switching (**Fig. 4AB**), the greater persistence of generalists over time (**Fig. 4CD**), and the enrichment of counter-defense mechanisms (**Fig. 4E**) suggests that generalist viruses maintain a distinct lifestyle to their specialist counterparts, optimized for long-term survival in subsurface hydrothermal vent environments.

### Viruses encode different AMGs depending on target hosts

We next examined whether viruses encode distinct AMGs depending on whether they infect specific microbial hosts or infect diverse hosts. AMG composition varied substantially among viruses infecting different host phyla (Fig. 5A). However, viruses infecting certain phyla are AMG-rich across all categories, so a test comparing sulfur-AMG rates against the dataset as a whole would conflate genuine category-specific enrichment with generally elevated AMG content. We therefore tested whether the viruses infecting specific phyla were enriched in specific metabolic categories compared to their mean AMG composition. Focusing first on sulfur cycling given the well-documented sulfur-oxidizing chemolithoautotrophy of vent *Campylobacterota* (e.g. *Sulfurimonas* and *Sulfurovum*)^53–55^, we observed that 10.1% of viruses infecting *Campylobacterota* carried sulfur-cycling AMGs, whereas only 7.3% of viruses infecting other phyla carried them, though this raw comparison was not significant on its own (one-sided Fisher’s exact test, OR = 1.44, p = 0.12, n = 296 virus-phylum pairs; **Fig. 5A**). We tested whether sulfur AMGs were over-represented in viruses infecting each phylum relative to all of the AMGs for that set of viruses. We did this analysis across the ten metabolic categories shown in **Fig 5A**, and found that sulfur AMGs were over-represented in Campylobacterota-infecting viruses beyond their baseline AMG composition (specificity OR = 1.77, p = 0.018, p_adj_ = 0.055) (**Fig. 5B**).

**Figure 5.**
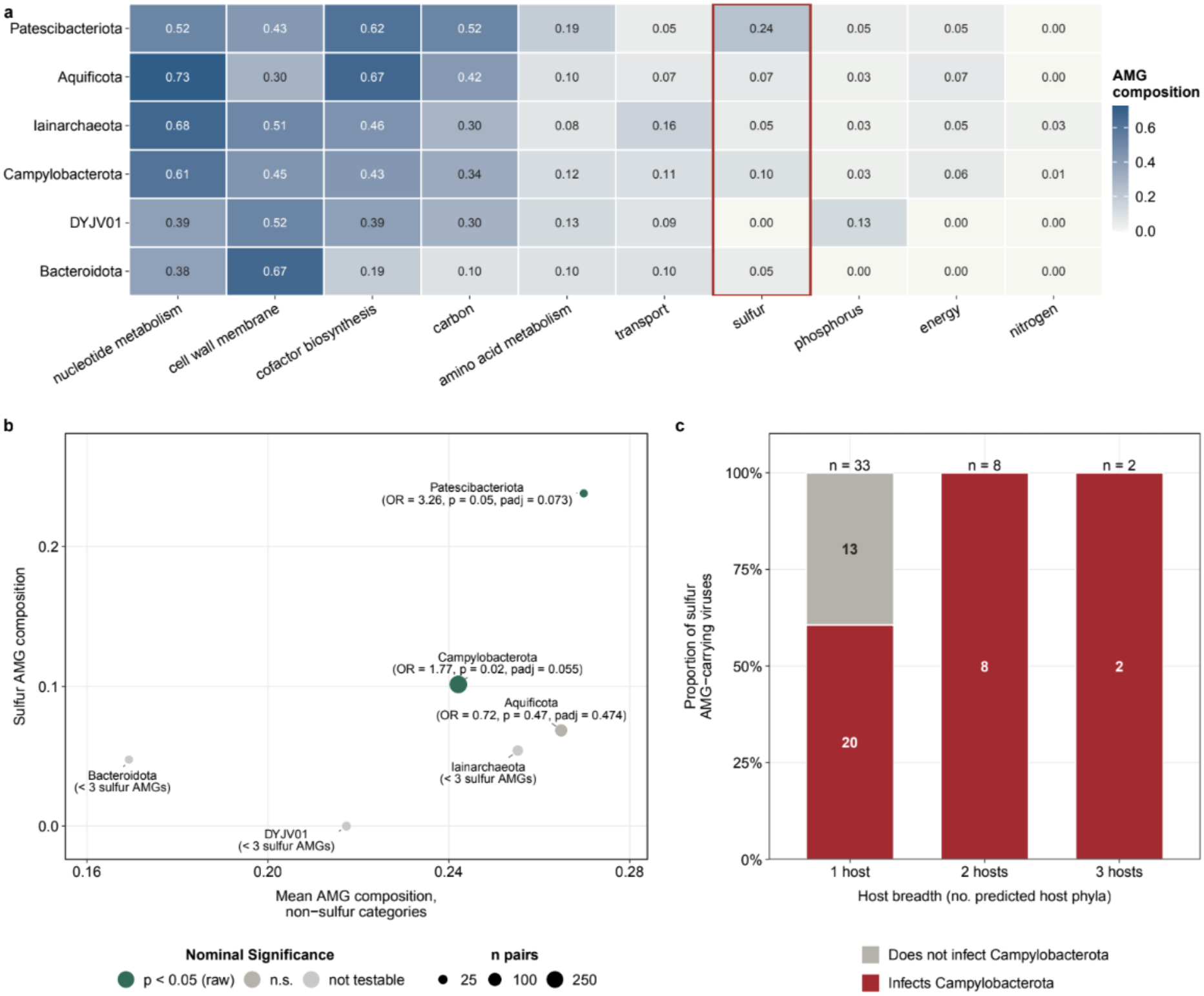
Sulfur-related AMG are most commonly identified in viruses infecting Campylobacterota. **a**. Heatmap of viral auxiliary metabolic gene (AMG) composition by host phylum (rows) and metabolic category (columns); the column for sulfur-related metabolic genes is outlined in red. **b**. Sulfur-related AMG composition versus mean AMG composition across non-sulfur categories, per phylum. Point size reflects the number of phylum–category pairs tested (n pairs). Labels state host phylum, odds ratio (OR), unadjusted raw p-value (p) and Benjamini-Hochberg false discovery rate (FDR) adjusted p-value (p_adj_). Point colour reflects nominal significance based on unadjusted p-values (green, raw p < 0.05; dark grey, not significant [n.s.]; light grey, not testable due to <3 sulfur AMGs). **c**. Proportion of sulfur-AMG-carrying viruses that infect Campylobacterota, classified by number of predicted host phyla (host breadth); counts are shown within bars and total *n* above each bar. All sulfur AMG-carrying viruses with host breadth ≥2 infect Campylobacterota, versus 61% (20/33) of single-host viruses (Fisher’s exact test, pooled OR = 5.79, *P* = 2.3 × 10⁻⁴; multi-host only, OR = ∞, *P* = 0.016).

We also observed that viruses infecting other phyla tended to carry a different set of AMGs. For example, viruses infecting lineages from the phylum Aquificota encoded a greater percentage of carbon-related AMGs than viruses infecting Campylobacterota (42.5% vs. 34.5%), and were also enriched in AMGs related to nucleotide metabolism (72.6% vs. 61.1%), and cofactor biosynthesis (67.1% vs. 43.2%) compared to those infecting Campylobacterota, but not sulfur (OR = 0.72, p = 0.47). These results indicate that the enrichment of sulfur-related AMGs in viruses infecting Campylobacterota reflects category-specific enrichment rather than a bias due to the high number of AMGs in viruses infecting Campylobacterota. Viruses infecting Patescibacteriota also showed an over-representation of sulfur-related AMGs (23.8%, specificity OR = 3.26, p = 0.049, p_adj_ = 0.098). Viral lineages infecting Bacteroidota, DYJV01, and Iainarchaeota carried fewer than three sulfur-related AMGs each and were not testable.

In our analysis of AMGs across vent viruses, we observed that viruses infecting multiple phyla displayed distinct patterns. Generalist viruses carrying sulfur-related AMGs always included Campylobacterota among their hosts. Among the 43 viruses carrying sulfur-related AMGs, every one that infected more than one phylum also infected Campylobacterota (10/10), compared with 61% (20/33) of those infecting a single phylum (Fisher’s exact test, OR = ∞, P = 0.016; Fig. 5C). The 13 viruses carrying sulfur-related genes that did not infect Campylobacterota were specialist viruses infecting only one microbial lineage. This strong association between sulfur AMGs and *Campylobacterota* hosts among generalist viruses prompted further investigation into what other AMGs characterize generalist viruses.

### Generalist viruses encode more abundant and diverse auxiliary metabolic genes

To more broadly characterize the viral auxiliary metabolic genes (AMGs), we compared mean pathway completeness across all microbial MAGs and viral MAGs (vMAGs) (**Fig. 6A**). Overall, viral AMGs showed relatively higher completeness in modules related to glycan metabolism, lipid metabolism, and carbohydrate metabolism relative to other KEGG modules, a pattern that broadly mirrored the relative completeness of these same categories in the microbial MAGs. At the level of individual KEGG pathways, the most commonly represented categories among viral AMGs were genetic information processing, signaling and cellular processes, and nucleotide metabolism (**Supplementary Fig. 6A**). The most frequently detected AMGs were RNR α (K00525; found in 10.7% of vMAGs), coding for the large catalytic subunit of ribonucleotide reductase, and thymidylate synthase (K03465; 10.5%), which is responsible for converting dUMP to dTMP. Both of these genes are part of the two most commonly found KEGG modules, Pyrimidine dNTP (M00938, found in 24.6% of vMAGs), and Deoxyribonucleotide (M00053, 11.6%).

**Figure 6.**
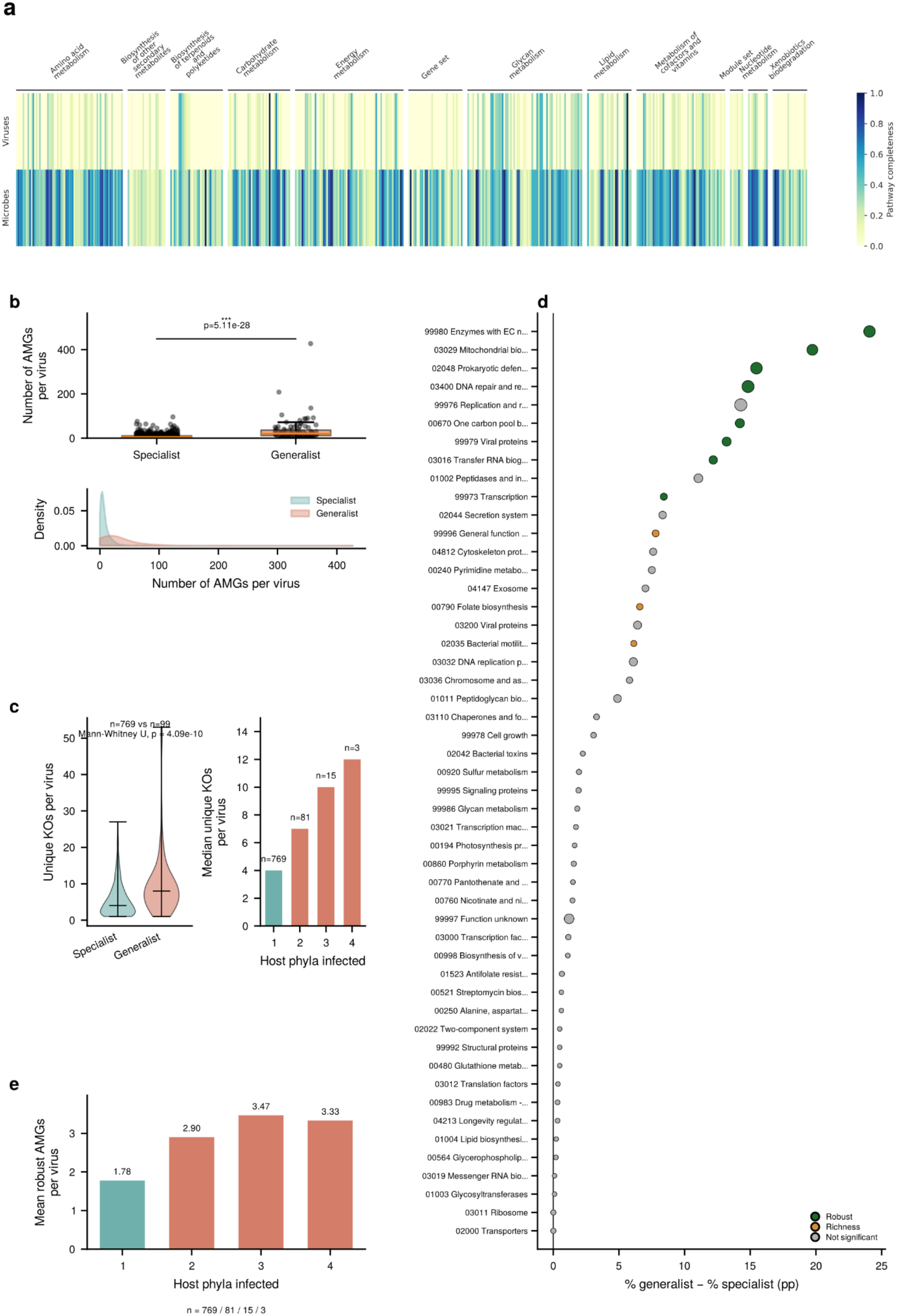
Viral AMG repertoire scales with host range. **a.** Metabolic pathway completeness across functional categories for viruses (top) versus their microbial hosts (bottom), illustrating the comparatively narrow and sparse metabolic potential encoded by viral genomes. **b**. Total AMG count per virus, single-phylum (specialist) versus multi-phylum (generalist) viruses (top, Mann-Whitney U test, p=2.49×10^-20^) and corresponding density distribution (bottom). **c**. Number of unique KOs per virus according to the number of phyla they infect (left; Mann-Whitney U test, p=4.09×10-10) and the median number of unique KOs per virus as a function of the number of phyla the virus infects, showing an increase from 1 to 4 host phyla (right). **d**. Pathway-level enrichment of AMGs in generalist versus specialist viruses (percentage-point difference in prevalence), tested using a three-stage framework (Fisher’s exact test, permutation test, and richness-matched subsampling). Dot size reflects the number of generalist viruses carrying each pathway; color indicates significance tier–ROBUST (survives all 3 tests, dark green), RICHNESS (explained by overall gene count, orange), NOMINAL (Fisher’s test only, light green) or not significant (grey). **e**. Mean coverage of ROBUST AMGs as a function of the number of phyla a virus infects, showing that the likelihood of carrying an AMG and the number of robust AMGs increases with the number of microbial phyla a virus infects. Sample sizes (n) indicate the number of viruses in each category.

Given this broad metabolic potential, we next asked whether AMG content differed according to viral host range. Multi-phylum (generalist) viruses carried significantly more total AMGs than single-phylum (specialist) viruses (Mann-Whitney U test, p = 2.49 × 10⁻^20^; **Fig. 6B**). Generalist viruses also encoded a higher diversity of AMGs within each viral genome: generalist viruses encoded significantly more unique KOs per virus than specialists (p = 4.09 × 10⁻^10^), with median unique KO count increasing uniformly with the number of host phyla infected, from a median of 4 KOs for single-host viruses to 12 for viruses infecting four host phyla (**Fig. 6C**).

To determine whether this enrichment reflected a genuine functional signal rather than simply reflecting generalists’ larger overall gene complement, we applied a three-stage statistical framework (Fisher’s exact test, a permutation test, and richness-matched subsampling) to identify pathways that were enriched in generalist viruses even after accounting for differences in total AMG count (**Fig. 6D**). Five pathway categories passed all three statistical tests (labeled “ROBUST” in the analyses): DNA repair and recombination proteins, one-carbon pool by folate, transfer RNA biogenesis, prokaryotic defense systems, and mitochondrial biogenesis. Both the presence and number of copies of these robustly enriched AMGs increased as the number of different host phyla increased, from viruses infecting a single host phylum through those infecting multiple (**Fig. 6E**). These results suggest that generalist viruses in this system are associated with not merely a larger AMG repertoire, but specifically an enriched capacity for self-sufficient DNA replication, defense, and translation machinery.

### Generalist viruses are more independent of host metabolism: the thyX and thyA case study

Among the five pathways significantly enriched in generalist viral lineages (**Fig. 6E**), the one carbon pool by folate pathway was of particular interest. This pathway includes two evolutionarily distinct but functionally redundant thymidylate synthase enzymes, ThyX and ThyA, which catalyze the production of the essential DNA precursor deoxythymidine 5′-monophosphate (dTMP) from deoxyuridine monophosphate (dUMP) ^56,57^. A significant body of work examining the function and distribution of these enzymes has established that while ThyA catalyzes reactions more efficiently than ThyX ^58^, ThyX maintains folate in its reduced form after catalysis, and thus organisms encoding *thyX* do not rely on the enzyme FolA, which reduces folate ^57^. In contrast, a functional folate recycling pathway (including *folA*) is a requirement for ThyA-mediated catalysis ^57,59–61^. Therefore, *thyX*-encoding viruses are not as reliant on host folate-recycling machinery. This unique advantage allows viruses carrying *thyX* to maintain DNA synthesis even in nutrient-deprived hosts where standard folate pathways are impaired ^62^. Thus, it seems possible that encoding *thyX* would act as an ‘insurance policy’ of sorts for a generalist virus such that it can synthesize nucleotide precursors even in the absence of a fully functional folate recycling pathway in any given microbial host. Of the 868 viruses encoding at least one AMG, 29 out of 99 generalist viruses (29.3%) carried *thyX*, roughly double the proportion of specialist viruses that carried *thyX* (15.1%, n=769, p < 0.001) **(Fig. 7A).**

**Figure 7.**
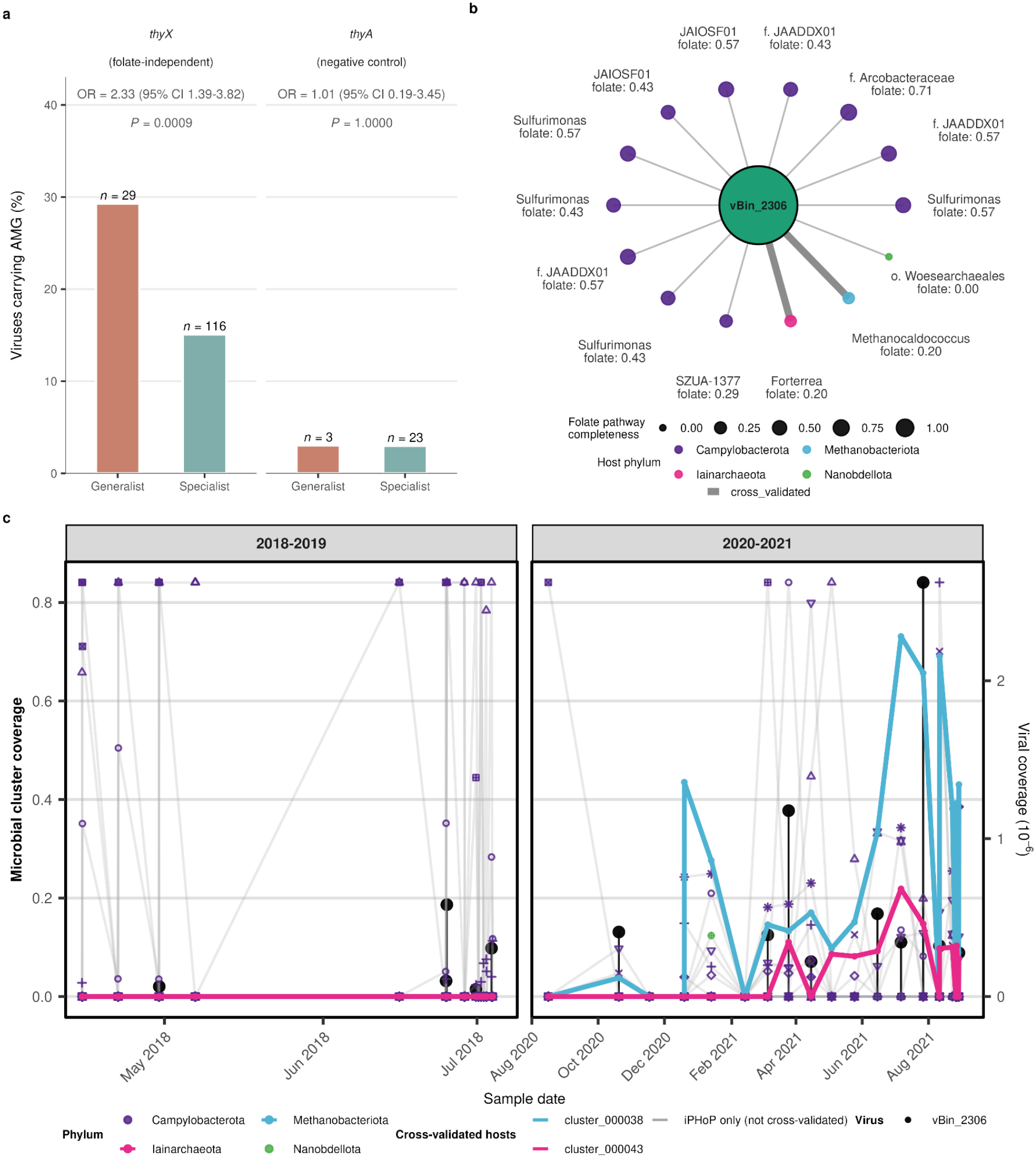
thyX enrichment in generalist viruses reflects a folate-independence strategy tied to host metabolic capacity. **a**. Percentage of viruses carrying thyX (folate-independent thymidylate synthase, left) versus thyA (folate-dependent, right; negative control) among generalist and specialist viruses. thyX is significantly enriched in generalists (OR = 2.33, p = 0.0009, Fisher’s exact test), while thyA shows no enrichment (OR = 1.01, p = 1.0000), consistent with folate-independence specifically (rather than generalism broadly) driving the pattern. **b.** Network of thyX-carrying generalist virus (vMAG_2306) and its predicted host bins (spoke nodes, colored by phylum), illustrating host-range breadth and variation in host folate pathway completeness (node size). The featured case study, vMAG_2306, infects six hosts spanning four phyla and two domains (Bacteria and Archaea), including hosts with substantially incomplete folate biosynthesis machinery (e.g., Iainarchaeota, folate completeness = 0.20). **c.** Time series analysis for vMag_2306 and hosts.

To further characterize this “insurance policy” observation, we compared the completion of the folate synthesis metabolic pathway across microbial hosts and their viruses. Since not all MAGs were fully complete (we applied a threshold of 70%), it was difficult to determine whether specific folate biosynthesis genes were enriched or not in host pools of generalist and specialist viruses. Instead, we examined the range of folate biosynthesis machinery completion among hosts infected by a *thyX*-carrying virus that was cross-validated as a generalist (vMAG_2306). One vMAG, vBin_2306, infects 4 distinct microbial phyla according to iPHoP, and the CRISPR-based cross-validation (network shown in **Fig. 3B**) validated two of those connections (**Fig. 7B**). The abundance of that vMAG and its microbial hosts is shown in **Fig. 7C**. The mean folate pathway completeness varied substantially between these microbial hosts, in some cases approaching zero, demonstrating how *thyX*-carrying viruses are capable of infecting hosts both with and without a complete folate biosynthesis pathway, showcasing their flexibility and demonstrating one mechanism by which they are able to infect multiple phyla.

## Discussion

Here we examined virus-host dynamics over two years in fluids from the subseafloor near a deep-sea hydrothermal vent. Many viruses in this system were predicted to infect hosts across phyla and even domains, and these generalists differ from specialists in several ways: they are more temporally persistent, encode more abundant and diverse auxiliary metabolic genes (AMGs), and carry a more diverse repertoire of counter-defense systems. Together, these results suggest that broad host range is a common and successful viral strategy in this dynamic subsurface habitat, in contrast to the specialist-dominated view that has emerged from culture-based studies and surface-ocean time series.

The temporal dynamics we observed differ from that of the sunlit ocean. Microbial communities in the subseafloor are relatively stable over time, but their variation was less predictable than microbial communities from surface habitats dominated by diurnal and seasonal cycles ^33,34,36^. Viral lineages were ephemeral, appearing and disappearing on timescales of weeks to days, in contrast to the long-term stability overlaid with seasonality that has been reported for viruses in surface habitats ^9,32^. Some of this apparent turnover could result from low metagenomic coverage. Taken together, these dynamics suggest that the “viral engine” ^63^ of the subsurface, including its effects on microbial mortality, organic matter transformation and carbon cycling, operates differently from that of surface waters.

Within this dynamic setting, we observed a highly interconnected virus-host network, with more cross-phylum infections than expected. True generalists are generally considered rare in marine systems because of receptor-binding trade-offs and host defense barriers ^64,65^. Under the antagonistic pleiotropy hypothesis, traits that expand host range carry fitness costs ^66^, and a recent survey of 242 marine Vibrio phage isolates found only one (0.4%) with a broad host range ^67^. Cross-phylum infection has been reported in a few systems ^31,68^, but here it was relatively common. Viral and host abundances tended to track one another, particularly when multiple hosts of generalist viruses were considered together, which may reflect viruses switching hosts over time.

Generalist viruses could be further distinguished through their gene content. Generalists encoded more diverse counter-defense systems, as might be expected if they encounter a wider range of host defenses. Generalist viruses carried more abundant and diverse AMGs per genome than specialists, and were more likely to encode *thyX*, which is less dependent on host folate-mediated one-carbon metabolism^69^. Such independence from host metabolic state could be advantageous for viruses infecting hosts with differing physiologies.

Finally, our results suggest that generalist viruses may often infect syntrophic or symbiotic partners. Campylobacterota frequently shared viruses with Patescibacteriota, a phylum of epibiotic lineages with minimal metabolisms. Deep-sea viruses are known to encode sulfur-related AMGs ^26^, and Patescibacteriota have acquired sulfur-related genes through horizontal gene transfer ^70^. Generalist viruses in our analysis often encoded sulfur-related AMGs. Because viruses are drivers of HGT through transduction and have been proposed as “highways” of gene exchange that allow hosts to rapidly acquire new metabolic capabilities, generalist viruses could facilitate gene transfer across phyla and thereby accelerate genomic innovation in microbes adapting to dynamic environments.

Two non-exclusive explanations may account for the prevalence of generalists. First, viruses in dense biofilms such as hydrothermal mats may have broad host ranges because of prolonged contact with phylogenetically distinct hosts, as has been previously suggested ^31^. Second, the dynamic, stochastic nature of vent habitats could favor viruses that can switch among hosts as host abundance fluctuates. The greater persistence of generalists is consistent with this second explanation, though we cannot yet separate it from the possibility that persistent viruses are simply easier to link to multiple hosts.

Several caveats apply: virus-host matches were based on computational predictions, and cross-phylum infections in these systems should be validated experimentally. Our results come from a single vent system over time, and the degree to which this varies geographically will be revealed with further analysis. Nevertheless, our results show that viruses in the subsurface near hydrothermal vents exhibit distinct temporal dynamics from their surface-ocean counterparts, and that generalist viruses are common and ecologically distinct from specialists. They underscore the value of time-resolved studies of virus-host interactions in the dark oceans, which harbors much of Earth’s microbial biomass ^10,11^.

## Methods

### Study site and sample collection

The Particle DNA Sampler (PPS, McLane Labs) is installed in the International District vent field at Axial Seamount, an active deep-sea volcano in the Northeast Pacific Ocean approximately 300 miles off the coast of Oregon, as part of the NSF Ocean Observatories Institute Regional Cabled Array (RCA) ^71,72^. The PPS sampler is installed with a sampler “cap” that is placed atop diffuse flow at the target vent site, which directs flow into the instrument. The PPS is equipped with 47mm McLane “pancake” style filter housings, loaded with 0.4µm PES filters, to immediately preserve the filter with RNALater upon sampling ^73,74^. The PPS DNA sampler has a sample capacity of 24 samples. Approximately six liters of fluid were pumped through the filters for each sample.

Annual maintenance cruises conducted as part of the RCA recovered the PPS sampler, collected filters, and re-deployed the sampler. Filters were removed from the PPS housing using sterile technique and stored at -80°C in fresh RNALater for subsequent processing. We collected and sequenced samples collected by the RAS-PPS sampler in 2018-2019 and 2020-2021. Sample date and time, lat/long, and temperatures are recorded in **Supplementary Table 1**.

### Sample processing and sequencing

All filters were stored at -80°C until further processing. DNA was extracted from half filters using the MasterPure Complete DNA and RNA Purification Kit (Biosearch Technologies). Samples were sequenced using Illumina NovaSeq to approximately 100 million reads per sample.

### Metagenome assembly and mapping

Paired-end reads were quality filtered using the illumina-utils library^75^ with the command iu-merge-pairs and the flag –enforce-Q30-check. Quality filtered paired-end reads were assembled on a per-sample basis using MEGAHIT v1.2.9 ^76^ with default settings. Assemblies with MEGAHIT, IDBA_UD ^77^, and Metaspades^78^ were evaluated with Quast^79^, and assemblies with MEGAHIT were selected for subsequent analysis as they had the largest N50 and number of contigs.

Reads were mapped back to metagenomes using bowtie2 v 2.4.1 ^80^ and samtools^81^ using default settings.

### Metagenome-assembled genome (MAG) binning, quality control, and dereplication

Individual metagenome-assembled genomes (MAGs) were isolated individually from each sample port using MetaBAT2 v 2.12.1 ^82^, yielding 3920 non-dereplicated MAGs. For MAG construction, reads from each sample were mapped to each set of contigs from all other samples. MAG quality was determined using the anvi-summarize feature in anvi’o ^83,84^. MAGs that were at least 75% complete and less than 10% redundant were included for future analysis and all others were excluded. The anvi-dereplicate-genomes feature with flags –similarity-threshold 0.96 and –program fastANI^85^ was used to further consolidate MAGs generated across sample ports. To determine the ideal similarity threshold, dereplications were run with similarity thresholds between 90% and 99%. We observed that the number of clusters leveled off after a similarity threshold of 96% (**Supplementary Fig. 7**), and so we selected 96% as our threshold. Before importing the MAGs into anvi’o, a contigs and merged profile database was generated for each sample port. The merged profile database was also created containing the main port mapped to itself, and one each for the reads from each other port mapped to the port of interest. These were done following the anvi’o “metagenomics” workflow. External MAGs from each port were imported using anvi-import-collection with the flag --contigs-mode.

### Microbial MAG taxonomy

We used GTDB-Tk^86^ to determine the taxonomy of all MAGs using the classify_wf workflow against the GTDB-Tk reference database (GTDB R226), with *Thermoproteota* designated as the archaeal outgroup for de novo tree placement.

### Microbial cluster coverage

Microbial cluster abundance profiles were generated from anvi’o abundance outputs across sampled ports and years. Abundance values for individual MAGs were extracted from the corresponding self-mapped samples. MAGs were grouped into 96% ANI dereplicated microbial clusters as described above, and abundance values were summed across MAGs within each cluster for each sample to generate microbial cluster abundances. Ports 23 and 24, which were blanks, were excluded from downstream analyses.

### Virus contig generation, clustering, and binning

Viral contigs were isolated from metagenomic contigs using VirSorter2^87^. Viral contig quality was assessed with CheckV^88^, and potential auxiliary metabolic genes were identified from those quality-checked contigs using DRAM-v^89^ following the Sullivan Lab SOP for viral sequence identification (https://dx.doi.org/10.17504/protocols.io.bwm5pc86). High and medium quality (Keep1 and Keep2) viral contigs were retained for further analysis.

Viral operational taxonomic units (vOTUs) were generated through the clustering of viral contigs. Local alignments of all viral contigs were generated using an all-vs-all blastn with flags -outfmt ’6 std qlen slen’ -max_target_seqs 10000. Finally, UCLUST-like clustering was generated through pairwise ANI of the local alignment using aniclust with a minimum average nucleotide identity of 95% and a minimum target coverage and query coverage of 85 and 0 respectively, using scripts provided with CheckV ^88^.

Viral MAGs (vMAGs) were generated and dereplicated with vRhyme^90^, using the “longest” dereplication method and the -b flag. These vMAGs were generated using viral contigs from all ports to allow for both dereplication and the highest chance of quality bins. All reads from all samples across the two sample years were mapped against the high and medium quality viral contigs using bowtie2 and samtools.

vMAG quality guidelines were based on the recommendations as per the vRhyme GitHub page. Size in kilobase pairs (kbps) and number of redundant proteins were used to generate quality cutoffs for the vMAGs. Those that had zero or one redundant protein were included as high quality vMAGs regardless of size. This group comprised a large majority of identified vMAGs (**Extended Data Table 2**). Those with two to four redundant proteins that were under 100 kbps were considered medium quality, and any vMAG under 100kbps with more than five redundant proteins was deemed likely contaminated. vMAGs over 100kbps were deemed sufficiently large that they were more likely to contain redundant proteins, and so those that had two to four redundant proteins were classified as large with low redundancy. Large vMAGs that contained between 4 and 15 redundant proteins were considered high redundancy. Any large vMAG with over 15 redundant proteins was considered likely contaminated. All vMAGs aside from those considered likely contaminated were retained for study. Any viral contigs that were not included in bins were retained as vOTUs.

### Characterization of viral AMGs

To characterize viral AMGs that had been identified using DRAM-v, KEGG orthology numbers were generated through anvi-estimate-metabolism in anvi’o. First a contigs database of all high and medium confidence viral contigs was generated with the flags –external-gene-calls, and –ignore-internal-stop-codons. This was done to generate the contigs database while maintaining the DRAM-v identified gene calls. The viral profile database was created containing the BAM files used to generate the vMAGs, and contigs from both vMAGs and vOTUs were imported into anvi’o with anvi-import-collection. Internal genomes files for both the vMAGs and vOTUs were generated with anvi-script-gen-genomes. The DRAM-v gene calls were annotated with KEGG orthology numbers through anvi-run-kegg-kofams. Viral AMG identification was conducted by running anvi-estimate-metabolism twice: first it was was run with the flags –matrix-format and –include-metadata to determine how the AMGs vary between viruses; the second run used flags –output-modes hits,modules,module_paths and --module-completion-threshold 0.1 in order to identify all potential AMGs present to allow for the connection to host metabolisms.

### Viral taxonomy

Network-based clustering of viral contigs was performed against the ProkaryoticViralRefSeq database (v230) using vConTACT3 (v3.1.6). ^91^ During execution, the core genome-to-genome network and protein clustering metrics were successfully generated; however, the automated taxonomic annotation module failed. This failure was driven by database schema incompatibilities arising from recent International Committee on Taxonomy of Viruses (ICTV) framework restructurings: specifically, the software’s inability to parse newly introduced higher-order taxa (e.g., the realms *Adnaviria*, *Duplodnaviria*, and *Monodnaviria*) during Gene-to-Bit-Genome-Alignment (GBGA) matrix initialization.

To circumvent this software limitation, we implemented a custom downstream curation workflow. Environmental contigs were assigned to the taxonomy of an NCBI reference genome only if they shared a high-confidence network edge, defined by a stringent threshold of >2 shared protein clusters^91^ and a network distance of <0.8.^92^ The accession numbers of the paired NCBI reference nodes were then extracted and programmatically queried against the NCBI Taxonomy database using the Entrez module in Biopython. This dynamic retrieval ensured all contigs were mapped to their most up-to-date ICTV phylum prior to relative abundance calculations.

### vMAG and vOTU coverage

vMAG and vOTU coverage profiles were generated by mapping metagenomic reads to viral contigs across samples. To account for differences in sequencing depth, average contig coverage was normalized by the total number of reads in the corresponding sample. For vOTUs, normalized coverage values were averaged across contigs assigned to the same vOTU within each sample. For vMAGs, normalized coverage values were summed across contigs assigned to the same vMAG within each sample. Ports 23 and 24, which served as blanks, were excluded from downstream analyses. The resulting abundance profiles were used for virus-host network and temporal correlation analyses.

### Generation of the virus-host infection network

Virus-host interactions were predicted using iPHoP v1.4.2^93^ with a custom host database. Metagenome-assembled genomes (MAGs) recovered from each of the samples were taxonomically classified using GTDB-Tk^86^ (using the classify_wf and de_novo_wf workflows) against the GTDB-Tk reference database, with *Thermoproteota* designated as the archaeal outgroup for de novo tree placement. Classified MAGs were then incorporated into the iPHoP reference database (June 2025 release) using the “iphop add_to_db” command, creating a custom database that included our host genomes. A combined fasta of all collected (and quality checked) viral contigs was subsequently submitted to iPHoP predict using this custom database to generate host predictions, which were filtered to retain only high-confidence virus-host interactions prior to downstream analysis. Because iPHoP integrates multiple prediction tools into a single output, method-specific confidence thresholds were applied to each prediction based on its source tool. For CRISPR-based predictions, interactions were retained only when the number of spacer mismatches (Score 1) was ≤1 and the spacer length (Score 2) was ≥25 bp, ensuring that only near-perfect spacer matches of sufficient length were included.^28,94^ For iPHoP-RF machine learning consensus predictions, a minimum confidence score (Score 1) of 0.90 and a maximum estimated false discovery rate (Score 2) of 0.05 were required. For WIsH k-mer based predictions, only interactions with a p-value (Score 2) ≤0.05 were retained. For RaFAH protein family network predictions, a minimum confidence score (Score 1) of 0.80 and a maximum estimated false discovery rate (Score 2) of 0.05 were applied. These thresholds follow best practices for each method and were chosen to minimize false positive host assignments while retaining biologically supported interactions.

We also identified putative virus-host interactions using BLASTN of CRISPR spacers extracted from microbial MAGs against all viral contigs. To do this, we first used the CRISPR Recognition Tool (CRT) ^93^ to identify putative CRISPR arrays in each microbial MAG. We extracted the CRISPR spacers for each MAG and conducted a BLASTN search of all of the CRISPR spacers for each MAG against all of the viral contigs. Only matches with a maximum e-value of 10^-5^ and with one mismatch or fewer were counted as hits, as per Emerson et al.^94^ and Thomas et al.^28^

For this analysis, we created two virus-host networks: the broad network based on all putative interactions identified with iPHoP, and a cross-validated network based only on interactions identified with both iPHoP and our BLASTN analysis.

### Abundance patterns of microbial and viral MAGs over time

Heatmaps were generated using R⁹⁵ to visualize abundance patterns of vMAGs and microbial clusters across the 2018–2019 and 2020–2021 time series. Samples were ordered by year and port number, excluding Ports 23 and 24, which were blanks. Populations were ranked by total abundance summed across all samples, and the 30 most abundant were plotted. Abundance values were log10-transformed following the addition of a pseudocount equal to one-tenth of the minimum nonzero abundance value in each dataset. This transformation retained zero values while improving visualization across the observed range of abundances.

To visualize temporal abundance relationships between viral lineages and their associated microbial hosts across the 2018 and 2020 time series, we generated virus-host predator/prey plots (**Fig. 2D, 3C, 4AB**). Candidate pairs were drawn from two complementary correlation analyses: an edge-level analysis, which correlates each individual virus against each predicted host across timepoints, and an aggregate analysis, which correlates the summed abundance of all viruses predicted to infect a given host against that host’s abundance. The edge-level analysis identifies which specific viral lineages track a host; the aggregate analysis indicates whether total viral pressure on a host tracks its abundance. For each target host, viruses were ranked by adjusted Spearman correlation coefficient from the edge-level analysis, and the most strongly correlated lineages from the stringent network were plotted. Both vMAGs and vOTUs were included. Occupancy, persistence and counter-defense analyses (Fig. 4c–e) were restricted to vMAGs; vOTUs were included only in the virus–host abundance plots (Fig. 4a,b).

The target microbial host MAG was mapped to its dereplicated microbial cluster using the dereplication table generated during MAG clustering. Additional predicted microbial hosts associated with the selected viruses were identified from high-confidence iPHoP host predictions and included in the visualization for ecological context in the supplement.

### Identification of anti-CRISPR and anti-immunity proteins in viral MAGs

To identify viral counter-defense mechanisms, predicted protein sequences from representative viral contigs were screened against two specialized databases: AcrDB^97^ (for <u>a</u>nti-<u>CR</u>ISPR proteins) and the APIS^98^ database (<u>a</u>nti-<u>p</u>rokaryotic-immune-<u>s</u>ystem). Sequence similarity searches were performed using DIAMOND blastp (v2.1.8.162) –as recommended by APIS documentation–with strict alignment filtering criteria.

Alignments were retained only if they exhibited an e-value ≤ 10⁻^10^ and a minimum sequence identity of 30%. This search yielded 81 pairwise alignments against AcrDB and 439 pairwise alignments against the APIS database. Following the protein-level annotation, the positive hit contigs were mapped back to their respective viral cluster and bin profiles to determine the distribution of anti-defense systems across the vMAGs.

### Import of MAGs into anvi’o

After the MAGs were obtained and classified, they were then imported into anvi’o (version 8). This was done with the immediate purpose of providing an easy method to obtain compositional data of the MAGs across the time series in order to understand relative abundance over time. It additionally serves the dual purpose of opening up the suite of analyses possible in anvi’o to be undergone in future. The established metagenomics workflow was followed (the creation of a contigs database which is merged with a number of profiles) to import the bins into anvi’o, taking into account that steps like assembly, mapping, and binning, had already been done. As a result, the following workflow was utilized (default parameters were used unless otherwise noted): anvi-script-reformat-fasta with added flags -l 0 and –report-file, anvi-gen-contigs-database, anvi-run-hmms, anvi-run-ncbi-cogs, anvi-profile where a profile was created for every other sample included, anvi-merge where all the profiles were included, anvi-import-collection with --contigs-mode to include the already created MAGs, and finally anvi-summarize. Additionally, internal genomes files for MAGs in each port were generated through anvi-script-gen-genomes-file.

### Metabolism Estimation

The metabolic potential of each MAG was determined using anvi’o. For each port, we categorized genes in the contigs database using anvi-run-kegg-kofams, then we ran anvi-estimate-metabolism on an internal genomes file containing all MAGs across ports with metadata included. This matrix was used to generate the metabolic PCA (**Fig 1d**). Aniv-estimate-metabolism was run a second time with flags --output-modes hits,modules,module_paths and --module-completion-threshold 0.1 for analyses involving comparison of microbial pathways to viral AMGs.

## Acknowledgements

Support for this project was provided by the National Science Foundation under CAREER award number 2045697. Julie Huber, Emily Reddington, Amy Smith, Alice Lin, Kevin Vasquez Cruz, Monica Law, and Nivanthi Wijetunga assisted with DNA extraction and PCR. DNA sequencing was conducted by the Northwest Genomics Center at the University of Washington.

## Data Availability Statement

All metagenomic sequence data was submitted to the NCBI SRA under project accession number PRJNA1001906. Information about each metagenome sample number and associated metadata are shared on the BCO-DMO website at https://www.bco-dmo.org/dataset/986882. All Extended Data Tables are shared on the FigShare associated with this manuscript at https://figshare.com/projects/_b_Generalist_viruses_with_distinct_ecological_strategies_persist_in_the_dynamic_subseafloor_b_/286018

## Author Contributions Statement

Conceptualization: REA

Investigation and analysis: MB, KO, AT, BC, TO

Visualization: MB, KO, AT

Supervision: REA Writing: MB, KO, REA

## References

1. Suttle, C. A. Marine viruses--major players in the global ecosystem. Nat. Rev. Microbiol. 5, 801–12 (2007).

2. Breitbart, M., Bonnain, C., Malki, K. & Sawaya, N. A. Phage puppet masters of the marine microbial realm. Nat. Microbiol. 3, 754–766 (2018).

3. Hurwitz, B. L. & U’Ren, J. M. Viral metabolic reprogramming in marine ecosystems. Curr. Opin. Microbiol. 31, 161–168 (2016).

4. Brum, J. R. et al. Ocean plankton. Patterns and ecological drivers of ocean viral communities. Science 348, 1261498 (2015).

5. Roux, S. et al. Ecogenomics and potential biogeochemical impacts of globally abundant ocean viruses. Nature 537, 689–693 (2016).

6. Flores, C. O., Valverde, S. & Weitz, J. S. Multi-scale structure and geographic drivers of cross-infection within marine bacteria and phages. ISME J. 7, 520–532 (2013).

7. Knowles, B. et al. Lytic to temperate switching of viral communities. Nature 531, 466–470 (2016).

8. Weitz, J. S., Beckett, S. J., Brum, J. R., Cael, B. B. & Dushoff, J. Lysis, lysogeny and virus–microbe ratios. Nature 549, E1–E3 (2017).

9. Ignacio-Espinoza, J. C., Ahlgren, N. A. & Fuhrman, J. A. Long-term stability and Red Queen-like strain dynamics in marine viruses. Nat. Microbiol. 1–7 (2019) doi:10.1038/s41564-019-0628-x.

10. Bar-On, Y. M., Phillips, R. & Milo, R. The biomass distribution on Earth. Proc. Natl. Acad. Sci. U. S. A. 115, 6506–6511 (2018).

11. Kallmeyer, J., Pockalny, R., Adhikari, R. R., Smith, D. C. & D’Hondt, S. Global distribution of microbial abundance and biomass in subseafloor sediment. Proc. Natl. Acad. Sci. U. S. A. 109, 16213–6 (2012).

12. Flemming, H.-C. & Wuertz, S. Bacteria and archaea on Earth and their abundance in biofilms. Nat. Rev. Microbiol. 17, 247–260 (2019).

13. Deming, J. & Baross, J. Deep-sea smokers: Windows to a subsurface biosphere? Geochim. Cosmochim. Acta 57, 3219–3230 (1993).

14. Huber, J. A. & Holden, J. F. Modeling the impact of diffuse vent microorganisms along mid-ocean ridges and flanks. in Modeling Hydrothermal Processes at Oceanic Spreading Ridges (eds Lowell, R. P., Seewald, J. S., Metaxas, A. & Perfit, M. R.) 215–231 (American Geophysical Union Press, Washington, D.C., 2008).

15. Baross, J. A. & Hoffman, S. E. Submarine hydrothermal vents and associated gradient environments as sites for the origin and evolution of life. Orig. Life Evol. Biospheres 15, 327–345 (1985).

16. Jannasch, H. W. & Motti, M. J. Geomicrobiology of deep-sea hydrothermal vents. J Geophys Res 85, 1443 (1980).

17. Dick, G. J. The microbiomes of deep-sea hydrothermal vents: distributed globally, shaped locally. Nat. Rev. Microbiol. 17, 271–283 (2019).

18. Tagliabue, A. et al. Hydrothermal contribution to the oceanic dissolved iron inventory. Nat. Geosci. 3, 252–256 (2010).

19. Fitzsimmons, J. N. et al. Iron persistence in a distal hydrothermal plume supported by dissolved–particulate exchange. Nat. Geosci. 10, 195–201 (2017).

20. Elderfield, H. & Schultz, A. Mid-Ocean Ridge Hydrothermal Fluxes and the Chemical Composition of the Ocean. Annu. Rev. Earth Planet. Sci. 24, 191–224 (1996).

21. Von Damm, K. L. Seafloor hydrothermal activity: black smoker chemistry and chimneys. Annu. Rev. Earth Planet. Sci. 18, 173–204 (1990).

22. Ortmann, A. C. & Suttle, C. a. High abundances of viruses in a deep-sea hydrothermal vent system indicates viral mediated microbial mortality. Deep Sea Res. Part I Oceanogr. Res. Pap. 52, 1515–1527 (2005).

23. Anderson, R. E., Sogin, M. L. & Baross, J. A. Evolutionary strategies of viruses and cells in hydrothermal systems revealed through metagenomics. PLoS ONE 9, e109696 (2014).

24. Williamson, S. J. et al. Lysogenic virus–host interactions predominate at deep-sea diffuse-flow hydrothermal vents. ISME J. 2, 1112–1121 (2008).

25. Labonté, J. M. et al. Single Cell Genomics-Based Analysis of Gene Content and Expression of Prophages in a Diffuse-Flow Deep-Sea Hydrothermal System. Front. Microbiol. 10, 1262 (2019).

26. Anantharaman, K. et al. Sulfur Oxidation Genes in Diverse Deep-Sea Viruses. Science 344, 757–760 (2014).

27. He, T., Li, H. & Zhang, X. Deep-Sea Hydrothermal Vent Viruses Compensate for Microbial Metabolism in Virus-Host Interactions. mBio 8, e00893–17 (2017).

28. Thomas, E., Anderson, R. E., Li, V., Rogan, L. J. & Huber, J. A. Diverse Viruses in Deep-Sea Hydrothermal Vent Fluids Have Restricted Dispersal across Ocean Basins. mSystems 6, (2021).

29. Cheng, R. et al. Virus diversity and interactions with hosts in deep-sea hydrothermal vents. Microbiome 10, 235 (2022).

30. Langwig, M. V. et al. Endemism shapes viral ecology and evolution in globally distributed hydrothermal vent ecosystems. Nat. Commun. 16, 4076 (2025).

31. Hwang, Y., Roux, S., Coclet, C., Krause, S. J. E. & Girguis, P. R. Viruses interact with hosts that span distantly related microbial domains in dense hydrothermal mats. Nat. Microbiol. 8, 946–957 (2023).

32. Zhou, Z. et al. Unravelling viral ecology and evolution over 20 years in a freshwater lake. Nat. Microbiol. 10, 231–245 (2025).

33. Gilbert, J. A. et al. Defining seasonal marine microbial community dynamics. ISME J. 6, 298–308 (2012).

34. Fuhrman, J. A., Cram, J. A. & Needham, D. M. Marine microbial community dynamics and their ecological interpretation. Nat. Rev. Microbiol. 13, 133–146 (2015).

35. Yeh, Y.-C. & Fuhrman, J. A. Contrasting diversity patterns of prokaryotes and protists over time and depth at the San-Pedro Ocean Time series. ISME Commun. 2, 36 (2022).

36. Rohwer, R. R. et al. Two decades of bacterial ecology and evolution in a freshwater lake. Nat. Microbiol. 10, 246–257 (2025).

37. Cai, R., Zhang, J., Liu, R. & Sun, C. Metagenomic Insights into the Metabolic and Ecological Functions of Abundant Deep-Sea Hydrothermal Vent DPANN Archaea. Appl. Environ. Microbiol. 87, e03009–20 (2021).

38. Zhou, Z., St. John, E., Anantharaman, K. & Reysenbach, A.-L. Global patterns of diversity and metabolism of microbial communities in deep-sea hydrothermal vent deposits. Microbiome 10, 241 (2022).

39. Zhang, I. H. et al. Uncultivated DPANN archaea are ubiquitous inhabitants of global oxygen-deficient zones with diverse metabolic potential. mBio 15, e02918–23 (2024).

40. Galambos, D., Anderson, R. E., Reveillaud, J. & Huber, J. A. Genome-resolved metagenomics and metatranscriptomics reveal niche differentiation in functionally redundant microbial communities at deep-sea hydrothermal vents. Environ. Microbiol. 21, 4395–4410 (2019).

41. Louca, S. et al. Function and functional redundancy in microbial systems. *Nat*. Ecol. Evol. 2, 1 (2018).

42. Biggs, C. R. et al. Does functional redundancy affect ecological stability and resilience? A review and meta-analysis. Ecosphere 11, e03184 (2020).

43. Wu, Z. et al. Unveiling the unknown viral world in groundwater. Nat. Commun. 15, (2024).

44. Dion, M. B., Oechslin, F. & Moineau, S. Phage diversity, genomics and phylogeny. Nat. Rev. Microbiol. 18, 125–138 (2020).

45. Krupovic, M. et al. Adnaviria: a New Realm for Archaeal Filamentous Viruses with Linear A-Form Double-Stranded DNA Genomes. J. Virol. 95, 10.1128/jvi.00673-21 (2021).

46. Burstein, D. et al. Major bacterial lineages are essentially devoid of CRISPR-Cas viral defence systems. Nat. Commun. 7, 10613 (2016).

47. Philippe, C. et al. A truncated anti-CRISPR protein prevents spacer acquisition but not interference. Nat. Commun. 13, 2802 (2022).

48. Holmfeldt, K. et al. The Fennoscandian Shield deep terrestrial virosphere suggests slow motion ‘boom and burst’ cycles. *Commun*. Biol. 4, 307 (2021).

49. Wu, Z., Liu, S. & Ni, J. Metagenomic characterization of viruses and mobile genetic elements associated with the DPANN archaeal superphylum. Nat. Microbiol. 9, 3362–3375 (2024).

50. Lin, Z.-L. et al. Biogeography and host interactions of CPR and DPANN viruses in acid mine drainage sediments. Nat. Commun. 16, 10492 (2025).

51. Besteman, M. S. et al. Uncovering syntrophic potential from genome-resolved metagenomics of suspended and granular anaerobic digestion sludges. FEMS Microbiol. Ecol. 102, fiag052 (2026).

52. Deng, C., Hu, J., Chen, Q., Zhou, S. & Ni, J. Expanded global groundwater microbial diversity reveals bioprospecting potential. Cell Rep. 45, 116760 (2026).

53. Yamamoto, M. & Takai, K. Sulfur Metabolisms in Epsilon- and Gamma-Proteobacteria in Deep-Sea Hydrothermal Fields. Front. Microbiol. 2, (2011).

54. Sievert, S. M., Hügler, M., Taylor, C. D. & Wirsen, C. O. Sulfur Oxidation at Deep-Sea Hydrothermal Vents. in Microbial Sulfur Metabolism (eds Dahl, C. & Friedrich, C. G.) 238–258 (Springer, Berlin, Heidelberg, 2008). doi:10.1007/978-3-540-72682-1_19.

55. Meyer, J. L. & Huber, J. A. Strain-level genomic variation in natural populations of Lebetimonas from an erupting deep-sea volcano. ISME J. 8, 867–80 (2014).

56. Stern, A. et al. An Evolutionary Analysis of Lateral Gene Transfer in Thymidylate Synthase Enzymes. Syst. Biol. 59, 212–225 (2010).

57. Myllykallio, H. et al. An Alternative Flavin-Dependent Mechanism for Thymidylate Synthesis. Science 297, 105–107 (2002).

58. Hunter, J. H., Gujjar, R., Pang, C. K. T. & Rathod, P. K. Kinetics and Ligand-Binding Preferences of Mycobacterium tuberculosis Thymidylate Synthases, ThyA and ThyX. PLOS ONE 3, e2237 (2008).

59. Fivian-Hughes, A. S., Houghton, J. & Davis, E. O. Mycobacterium tuberculosis thymidylate synthase gene thyX is essential and potentially bifunctional, while thyA deletion confers resistance to p-aminosalicylic acid. Microbiology 158, 308–318 (2012).

60. Giladi, M., Bitan-Banin, G., Mevarech, M. & Ortenberg, R. Genetic evidence for a novel thymidylate synthase in the halophilic archaeon Halobacterium salinarum and in Campylobacter jejuni. FEMS Microbiol. Lett. 216, 105–109 (2002).

61. Bhattacharya, B., Giri, N., Mitra, M. & Das Gupta, S. K. Cloning, characterization and expression analysis of nucleotide metabolism-related genes of mycobacteriophage L5. FEMS Microbiol. Lett. 280, 64–72 (2008).

62. Filée, J. et al. Bacterial origins of thymidylate metabolism in Asgard archaea and Eukarya. Nat. Commun. 14, 838 (2023).

63. Mojica, K. D. A. & Brussaard, C. P. D. Marine Viruses and Their Role in Marine Ecosystems and Carbon Cycling. Annu. Rev. Mar. Sci. 18, 351–380 (2026).

64. Maurin, A. et al. Convergent evolution during host range expansion and virulence increase in a Salmonella bacteriophage. 2024.03.13.584857 Preprint at 10.1101/2024.03.13.584857 (2025).

65. Koskella, B. & Meaden, S. Understanding Bacteriophage Specificity in Natural Microbial Communities. Viruses 5, 806–823 (2013).

66. Elena, S. F., Agudelo-Romero, P. & Lalić, J. The Evolution of Viruses in Multi-Host Fitness Landscapes. Open Virol. J. 3, 1–6 (2009).

67. Bernard, C. et al. Adaptive genomic plasticity in large-genome, broad-host–range vibrio phages. ISME J. 19, wraf063 (2025).

68. Malki, K. et al. Bacteriophages isolated from Lake Michigan demonstrate broad host-range across several bacterial phyla. Virol. J. 12, 164 (2015).

69. Myllykallio, H., Leduc, D., Filee, J. & Liebl, U. Life without dihydrofolate reductase FolA. Trends Microbiol. 11, 220–223 (2003).

70. Gios, E., Mosley, O. E., Takeuchi, N. & Handley, K. M. Genetic exchange shapes ultra-small Patescibacteria metabolic capacities in the terrestrial subsurface. mSystems 10, e00046–25 (2025).

71. Kelley, D. S., Delaney, J. R. & Juniper, S. K. Establishing a new era of submarine volcanic observatories: Cabling Axial Seamount and the Endeavour Segment of the Juan de Fuca Ridge. Mar. Geol. 352, 426–450 (2014).

72. Trowbridge, J. et al. The Ocean Observatories Initiative. Front. Mar. Sci. 6, (2019).

73. Cowen, J. P. et al. Advanced instrument system for real-time and time-series microbial geochemical sampling of the deep (basaltic) crustal biosphere. Deep Sea Res. Part I Oceanogr. Res. Pap. 61, 43–56 (2012).

74. Akerman, N. H., Butterfield, D. A. & Huber, J. A. Phylogenetic diversity and functional gene patterns of sulfur-oxidizing subseafloor Epsilonproteobacteria in diffuse hydrothermal vent fluids. Front. Microbiol. 4, (2013).

75. Eren, A. M., Vineis, J. H., Morrison, H. G. & Sogin, M. L. A filtering method to generate high quality short reads using illumina paired-end technology. PloS One 8, e66643 (2013).

76. Li, D., Liu, C.-M., Luo, R., Sadakane, K. & Lam, T.-W. MEGAHIT: an ultra-fast single-node solution for large and complex metagenomics assembly via succinct de Bruijn graph. Bioinformatics 31, 1674–1676 (2015).

77. Peng, Y., Leung, H. C. M., Yiu, S. M. & Chin, F. Y. L. IDBA-UD: a de novo assembler for single-cell and metagenomic sequencing data with highly uneven depth. Bioinformatics 28, 1420–1428 (2012).

78. Nurk, S., Meleshko, D., Korobeynikov, A. & Pevzner, P. A. metaSPAdes: a new versatile metagenomic assembler. Genome Res. 27, 824–834 (2017).

79. Gurevich, A., Saveliev, V., Vyahhi, N. & Tesler, G. QUAST: quality assessment tool for genome assemblies. Bioinformatics 29, 1072–1075 (2013).

80. Langmead, B. & Salzberg, S. L. Fast gapped-read alignment with Bowtie 2. Nat. Methods 9, 357–9 (2012).

81. Li, H. et al. The Sequence Alignment/Map format and SAMtools. Bioinformatics 25, 2078–2079 (2009).

82. Kang, D. D., Froula, J., Egan, R. & Wang, Z. MetaBAT, an efficient tool for accurately reconstructing single genomes from complex microbial communities. PeerJ 3, e1165 (2015).

83. Eren, A. M. et al. Anvi’o: an advanced analysis and visualization platform for ‘omics data. PeerJ 3, e1319 (2015).

84. Eren, A. M. et al. Community-led, integrated, reproducible multi-omics with anvi’o. Nat. Microbiol. 6, 3–6 (2021).

85. Jain, C., Rodriguez-R, L. M., Phillippy, A. M., Konstantinidis, K. T. & Aluru, S. High throughput ANI analysis of 90K prokaryotic genomes reveals clear species boundaries. Nat. Commun. 9, 5114 (2018).

86. Chaumeil, P.-A., Mussig, A. J., Hugenholtz, P. & Parks, D. H. GTDB-Tk: a toolkit to classify genomes with the Genome Taxonomy Database. Bioinformatics 36, 1925–1927 (2019).

87. Roux, S., Enault, F., Hurwitz, B. L. & Sullivan, M. B. VirSorter: mining viral signal from microbial genomic data. PeerJ 3, e985 (2015).

88. Nayfach, S. et al. CheckV assesses the quality and completeness of metagenome-assembled viral genomes. Nat. Biotechnol. https://doi.org/10.1038/s41587-020-00774-7 (2020) doi:10.1038/s41587-020-00774-7.

89. Shaffer, M. et al. DRAM for distilling microbial metabolism to automate the curation of microbiome function. Nucleic Acids Res. 48, 8883–8900 (2020).

90. Kieft, K., Adams, A., Salamzade, R., Kalan, L. & Anantharaman, K. vRhyme enables binning of viral genomes from metagenomes. Nucleic Acids Res. 50, e83 (2022).

91. Bolduc, B. et al. Machine learning enables scalable and systematic hierarchical virus taxonomy. Nat. Biotechnol. 1–10 (2025) doi:10.1038/s41587-025-02946-9.

92. Aiewsakun, P., Adriaenssens, E. M., Lavigne, R., Kropinski, A. M. & Simmonds, P. Evaluation of the genomic diversity of viruses infecting bacteria, archaea and eukaryotes using a common bioinformatic platform: steps towards a unified taxonomy. J. Gen. Virol. 99, 1331–1343 (2018).

93. Roux, S. et al. iPHoP: An integrated machine learning framework to maximize host prediction for metagenome-derived viruses of archaea and bacteria. PLOS Biol. 21, e3002083 (2023).

94. Emerson, J. B. et al. Host-linked soil viral ecology along a permafrost thaw gradient. Nat. Microbiol. 1 (2018) doi:10.1038/s41564-018-0190-y.

95. R Core Team. R: A Language and Environment for Statistical Computing. (R Foundation for Statistical Computing, Vienna, Austria, 2025).

96. Doebeli, M., Jaque, E. C. & Ispolatov, Y. Boom-bust population dynamics increase diversity in evolving competitive communities. *Commun*. Biol. 4, 502 (2021).

97. Huang, L. et al. AcrDB: a database of anti-CRISPR operons in prokaryotes and viruses. Nucleic Acids Res. 49, D622–D629 (2021).

98. Yan, Y., Zheng, J., Zhang, X. & Yin, Y. dbAPIS: a database of anti-prokaryotic immune system genes. Nucleic Acids Res. 52, D419–D425 (2024).

