## Supplementary Materials for "Generalist viruses with distinct ecological strategies persist in the dynamic subseafloor"

**The Supplementary Materials include the following:**

Supplementary Table 1

Supplementary Figures 1-7

Extended Data Tables 1-3 are shared on the FigShare site associated with this manuscript at https://figshare.com/projects/_b_Generalist_viruses_with_distinct_ecological_strategies_persist_in_the_dynamic_subseafloor_b_/286018

**Supplementary Table 1. Summary of metagenomic samples and associated metadata.**

| Sample name | Sample date | Sample time (GMT) | Latitude | Longitude | Temperature (˚C) |
| --- | --- | --- | --- | --- | --- |
| 2018-2019_Port1 | 6/1/2019 | 0:08 | 45.926269 | -129.979033 | 106.5 |
| 2018-2019_Port2 | 6/3/2019 | 1:53 | 45.926269 | -129.979033 | 98.4 |
| 2018-2019_Port3 | 6/3/2019 | 3:50 | 45.926269 | -129.979033 | 104.9 |
| 2018-2019_Port4 | 6/5/2019 | 23:44 | 45.926269 | -129.979033 | 76 |
| 2018-2019_Port5 | 6/6/2019 | 3:46 | 45.926269 | -129.979033 | 86.4 |
| 2018-2019_Port6 | 6/6/2019 | 7:50 | 45.926269 | -129.979033 | 105.1 |
| 2018-2019_Port7 | 6/6/2019 | 13:27 | 45.926269 | -129.979033 | 97.5 |
| 2018-2019_Port8 | 6/6/2019 | 17:09 | 45.926269 | -129.979033 | 104.5 |
| 2018-2019_Port9 | 6/6/2019 | 21:04 | 45.926269 | -129.979033 | 97.9 |
| 2018-2019_Port10 | 6/7/2019 | 1:21 | 45.926269 | -129.979033 | 84.7 |
| 2018-2019_Port11 | 6/10/2019 | 1:10 | 45.926269 | -129.979033 | 77.1 |
| 2018-2019_Port12 | 6/15/2019 | 2:27 | 45.926269 | -129.979033 | 102.9 |
| 2018-2019_Port13 | 6/17/2019 | 16:14 | 45.926269 | -129.979033 | 97.1 |
| 2018-2019_Port14 | 6/22/2019 | 20:09 | 45.926269 | -129.979033 | 87 |
| 2018-2019_Port15 | 6/25/2019 | 6:36 | 45.926269 | -129.979033 | 75.3 |
| 2018-2019_Port16 | 7/1/2019 | 1:23 | 45.926269 | -129.979033 | 80.1 |
| 2018-2019_Port17 | 7/1/2019 | 6:20 | 45.926269 | -129.979033 | 68.1 |
| 2018-2019_Port18 | 7/2/2019 | 4:53 | 45.926269 | -129.979033 | 73.3 |
| 2018-2019_Port19 | 7/3/2019 | 3:15 | 45.926269 | -129.979033 | 72.4 |
| 2018-2019_Port20 | 7/3/2019 | 11:36 | 45.926269 | -129.979033 | 86.3 |
| 2018-2019_Port21 | 7/3/2019 | 13:00 | 45.926269 | -129.979033 | 86.7 |
| 2018-2019_Port22 | 7/3/2019 | 20:51 | 45.926269 | -129.979033 | 62.2 |
| 2020-2021_Port1 | 8/16/2020 | 2:20 | 45.926250 | -129.979097 | 53.6 |
| 2020-2021_Port2 | 10/20/2020 | 0:19 | 45.926250 | -129.979097 | 28.2 |
| 2020-2021_Port3 | 11/17/2020 | 1:58 | 45.926250 | -129.979097 | 36.5 |
| 2020-2021_Port4 | 12/19/2020 | 4:51 | 45.926250 | -129.979097 | 44.5 |

| | | | | | |
|---|---|---|---|---|---|
| 2020-2021_Port5 | 12/19/2020 | 6:17 | 45.926250 | -129.979097 | 47.9 |
| 2020-2021_Port6 | 1/13/2021 | 0:58 | 45.926250 | -129.979097 | 38.6 |
| 2020-2021_Port7 | 2/13/2021 | 1:53 | 45.926250 | -129.979097 | 27.7 |
| 2020-2021_Port8 | 3/6/2021 | 1:01 | 45.926250 | -129.979097 | 33.8 |
| 2020-2021_Port9 | 3/25/2021 | 6:03 | 45.926250 | -129.979097 | 22 |
| 2020-2021_Port10 | 4/14/2021 | 21:52 | 45.926250 | -129.979097 | 20.3 |
| 2020-2021_Port11 | 5/3/2021 | 21:16 | 45.926250 | -129.979097 | 11.9 |
| 2020-2021_Port12 | 5/24/2021 | 21:35 | 45.926250 | -129.979097 | 11.1 |
| 2020-2021_Port13 | 6/14/2021 | 23:55 | 45.926250 | -129.979097 | 9.4 |
| 2020-2021_Port14 | 7/6/2021 | 16:41 | 45.926250 | -129.979097 | 14.4 |
| 2020-2021_Port15 | 7/27/2021 | 2:06 | 45.926250 | -129.979097 | 11.2 |
| 2020-2021_Port16 | 8/11/2021 | 1:47 | 45.926250 | -129.979097 | 10.8 |
| 2020-2021_Port17 | 8/11/2021 | 3:46 | 45.926250 | -129.979097 | 9.8 |
| 2020-2021_Port18 | 8/22/2021 | 23:28 | 45.926250 | -129.979097 | 10 |
| 2020-2021_Port19 | 8/26/2021 | 1:23 | 45.926250 | -129.979097 | 13.1 |
| 2020-2021_Port20 | 8/26/2021 | 21:41 | 45.926250 | -129.979097 | 11.6 |
| 2020-2021_Port21 | 8/28/2021 | 16:18 | 45.926250 | -129.979097 | 7.2 |
| 2020-2021_Port22 | 8/28/2021 | 23:44 | 45.926250 | -129.979097 | 8 |

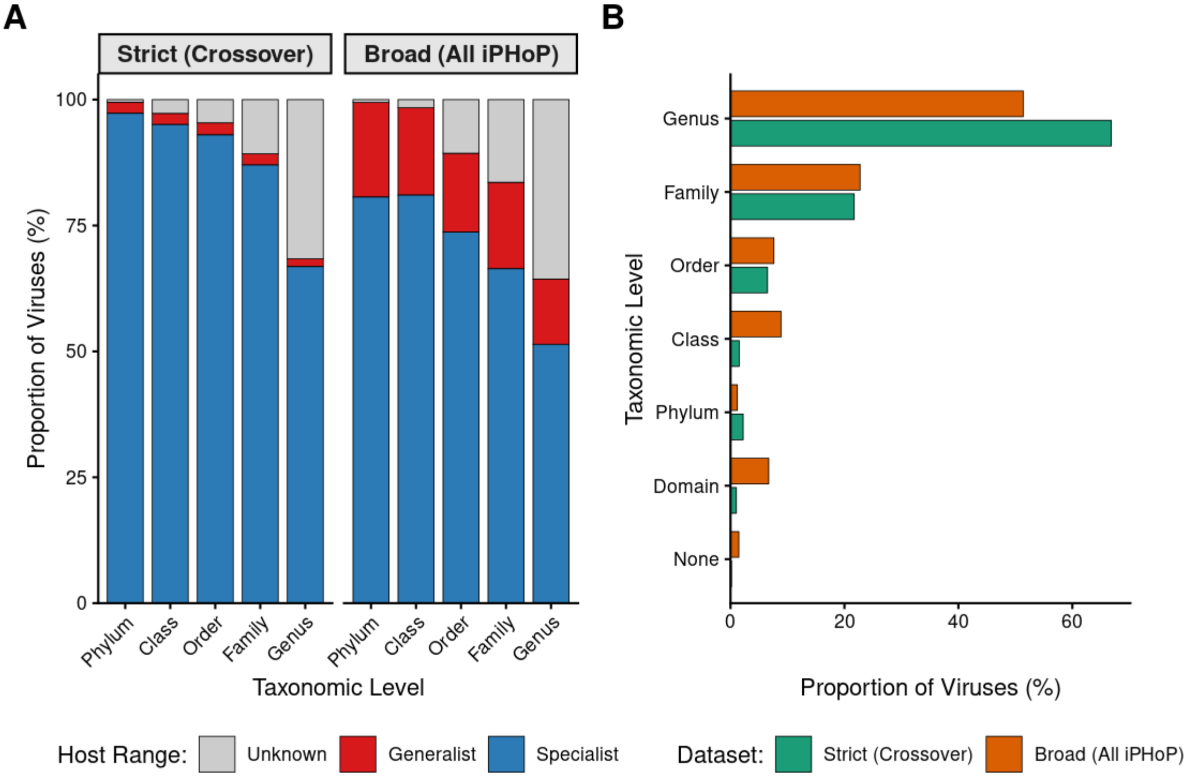


**Supplementary Figure 1 | Host range specificity of cross-validated and broad infection datasets. (A)** Viral host range by taxonomic rank for the cross-validated and the broad iPHoP datasets. “Generalist” viruses here are defined as viruses that infect more than one phylum; “specialist” viruses infect only one phylum. **(B)** Proportion of viruses infecting hosts across different taxonomic categories. For example, approximately 60% of viruses from the cross-validated (strict) network target microbes within the same genus; approximately 20% of viruses from the cross-validated (strict) network target microbes within the same taxonomic family, and so on.

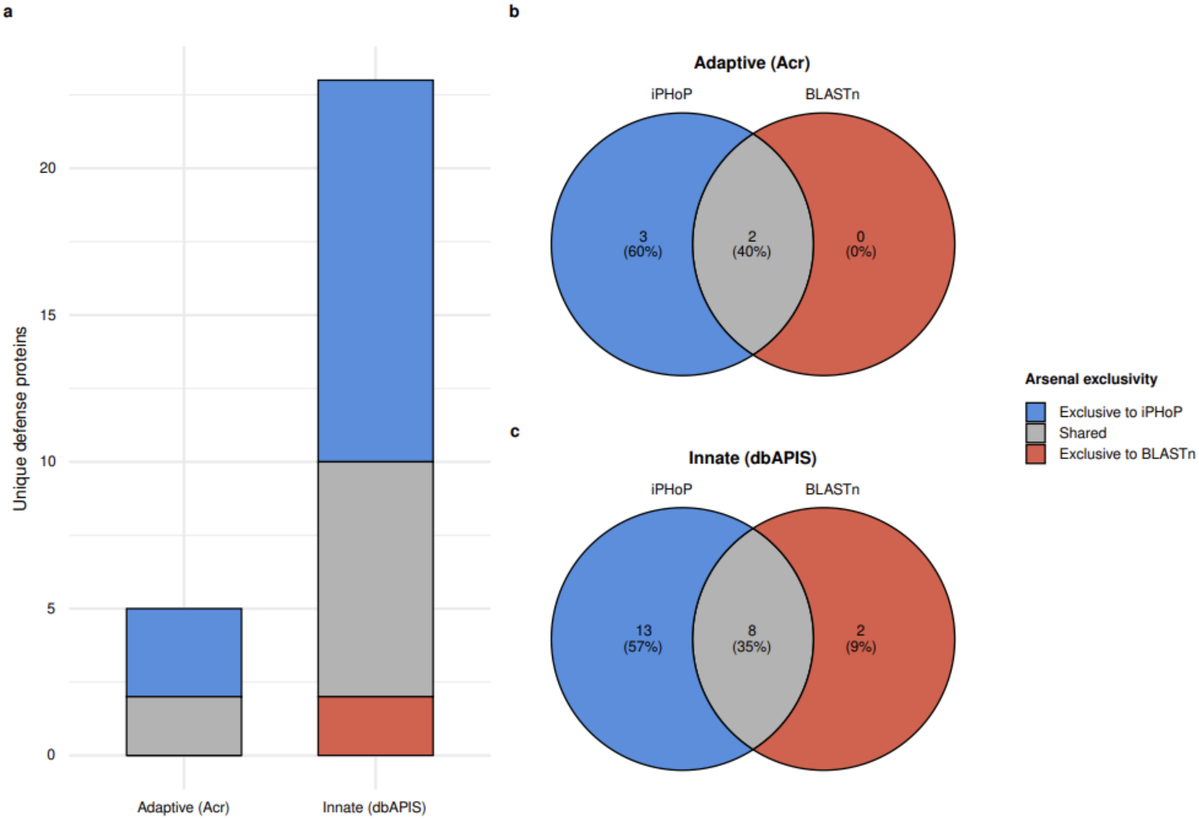


**Supplementary Figure 2 | iPHoP-only virus assignments recover a larger, more diverse counter-defense arsenal than BLASTn**. **(a)** Number of unique counter-defense genes detected using the Adaptive Anti-CRISPR (Acr) and Innate Anti-Defense (dbAPIS) databases. Bar charts are colored according to whether a given gene was found only among iPHoP-assigned viruses (blue), only among CRISPR-BLAST-assigned viruses (red), or both (grey). **(b, c)** Venn diagrams showing the same breakdown for the Acr **(b)** and dbAPIS **(c)** counter-defense genes, with the number and percentage of genes from each database falling into each category. Values are raw gene counts; no statistical test was applied.

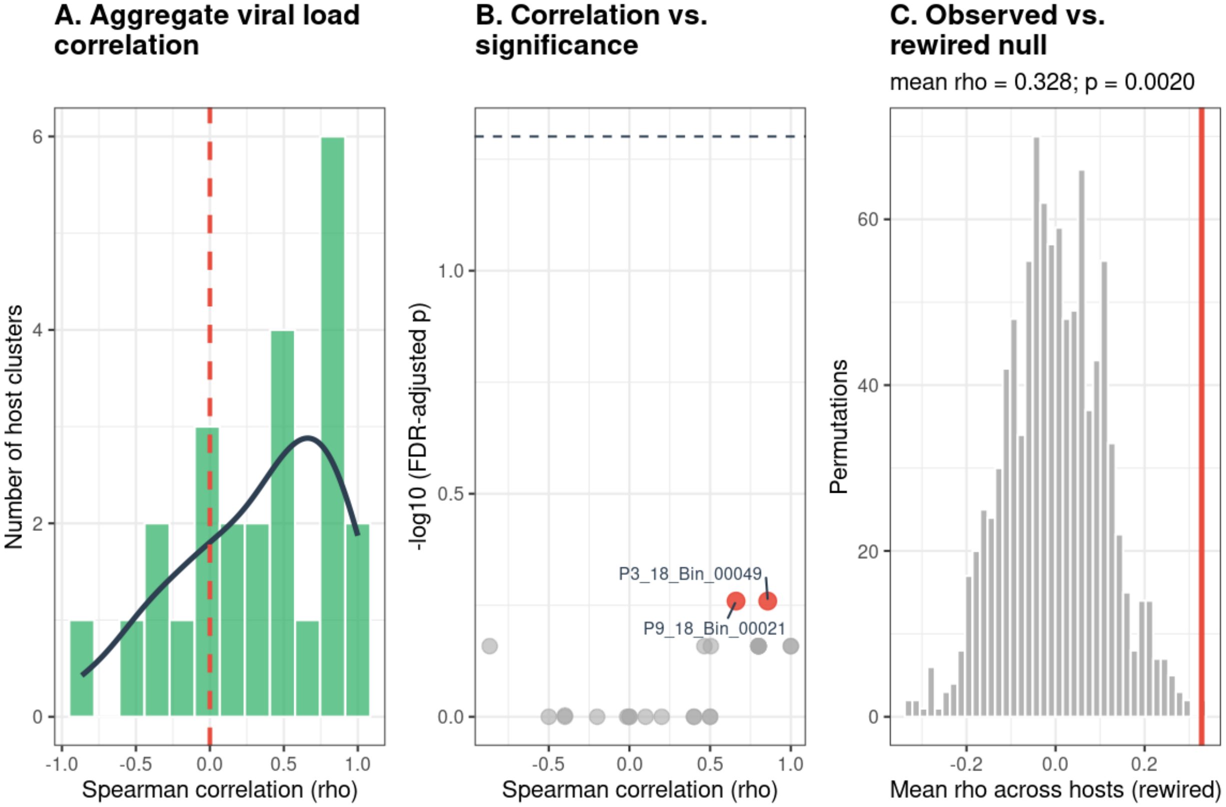


**Supplementary Figure 3 | Aggregate viral load correlates positively with host abundance over time.** For each host cluster in the stringent CRISPR-based virus–host network, the normalized coverages of all linked viruses were summed within each spatial–temporal sample to yield an aggregate viral load, which was then correlated with the host cluster's own mean coverage (Spearman's $\rho$). **(A)** Distribution of correlation coefficients across the 25 host clusters with at least three overlapping samples. The black line shows the kernel density estimate; the red dashed line marks zero correlation. The distribution is shifted positively (mean $\rho = 0.33$; one-sample Wilcoxon signed-rank test against zero, $p = 0.006$). **(B)** Correlation strength against statistical significance for the same 25 clusters; the dashed line marks $p = 0.05$. Red points indicate the two host clusters with the strongest positive correlations, P3_18_Bin_00049 ($\rho = 0.86$, $n = 7$) and P9_18_Bin_00021 ($\rho = 0.66$, $n = 10$); both reached uncorrected $p < 0.05$, but neither remained significant after FDR correction across 25 tests ($q = 0.55$). **(C)** Observed mean $\rho$ (red line) against a null distribution generated by randomly rewiring virus–host links while preserving virus and host degree (1,000 permutations). The null is centered on zero (mean = 0.001, SD = 0.061) and the observed shift exceeds it (empirical $p = 0.002$), indicating that the positive correlation reflects specific virus–host associations rather than shared variation in sequencing depth across sites.

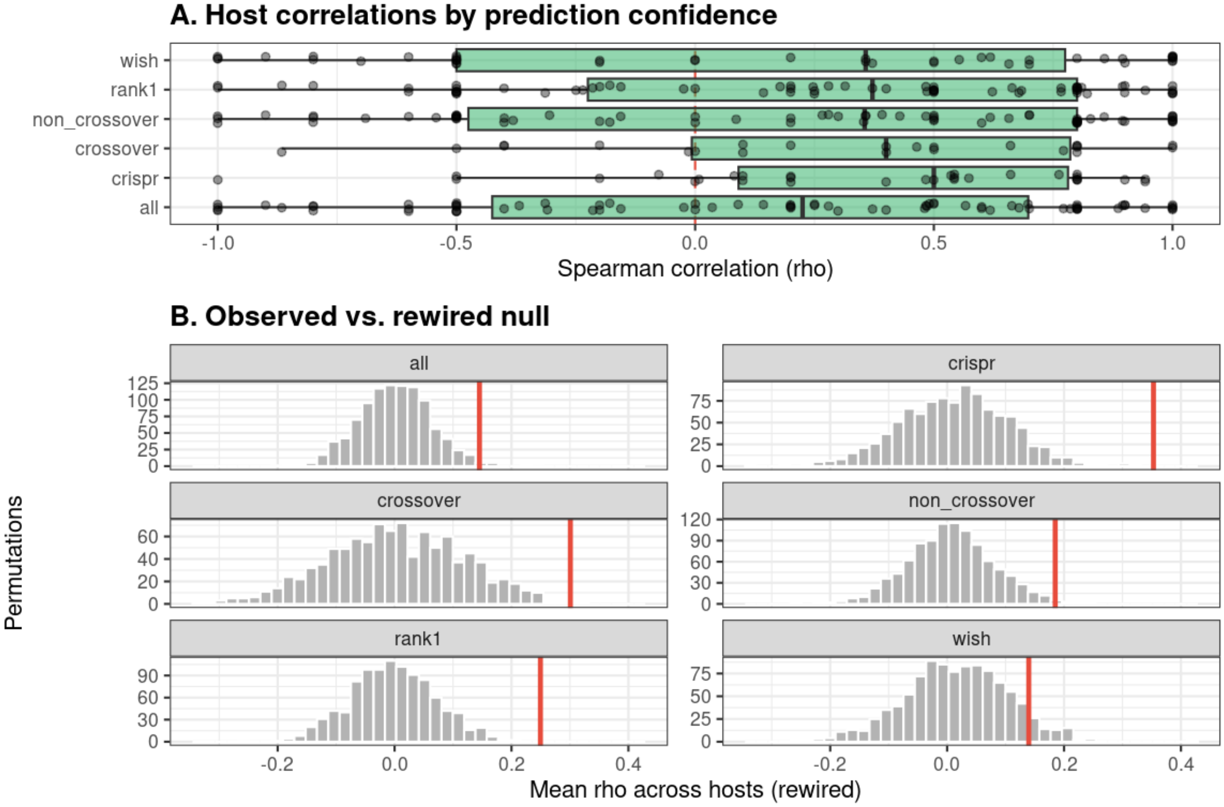


**Supplementary Figure 4 | The virus–host co-abundance signal tracks host-prediction confidence.** The aggregate viral load analysis was repeated on the iPHoP-predicted virus–host network (6,487 unique pairs), stratified by iPHoP prediction method and confidence. **(A)** Per-host Spearman correlations between aggregate viral load and host abundance, by prediction method; boxplots show the median and interquartile range, points show individual host clusters, and the red dashed line marks zero. **(B)** Observed mean $\rho$ for each iPHoP prediction method (red lines) against prediction method-specific null distributions generated by network rewiring (1,000 permutations each). Mean $\rho$ tracks prediction confidence: CRISPR-based predictions show the strongest shift ($\rho = 0.35$, $n = 31$ hosts, empirical $p = 0.001$), followed by pairs also present in the stringent crossover network ($\rho = 0.30$, $n = 23$, $p = 0.003$) and top-ranked predictions ($\rho = 0.25$, $n = 67$, $p = 0.001$). WIsH-only predictions within iPHoP, which rely on k-mer composition rather than direct sequence evidence of infection, show the weakest shift and are the only stratum that fails to exceed its null ($\rho = 0.14$, $n = 42$, $p = 0.074$). All null distributions are centered near zero. Strata are nested subsets of the full network and are therefore not independent tests.

**a**

| Rank | Phylum 1 | Phylum 2 | Viruses | % |
|---|---|---|---|---|
| 1 | Campylobacterota | JAGOBX01 | 143 | 21.60% |
| 2 | JAGOBX01 | Muiribacteriota | 92 | 13.90% |
| 3 | Campylobacterota | UBP6 | 84 | 12.69% |
| 4 | Campylobacterota | Muiribacteriota | 74 | 11.18% |
| 5 | Bacteroidota | Campylobacterota | 61 | 9.21% |
| 6 | Campylobacterota | Patescibacteriota | 59 | 8.91% |
| 7 | JAGOBX01 | UBP6 | 54 | 8.16% |
| 8 | JAGOBX01 | Patescibacteriota | 37 | 5.59% |
| 9 | Bacteroidota | JAGOBX01 | 28 | 4.23% |
| 10 | Campylobacterota | Iainarchaeota | 25 | 3.78% |
| 11 | Muiribacteriota | UBP6 | 24 | 3.63% |
| 12 | Campylobacterota | DYJV01 | 22 | 3.32% |
| 13 | Campylobacterota | Nanobdellota | 21 | 3.17% |
| 14 | Aquificota | Campylobacterota | 21 | 3.17% |
| 15 | Campylobacterota | Pseudomonadota | 21 | 3.17% |
| 16 | Bacteroidota | UBP6 | 20 | 3.02% |
| 17 | Patescibacteriota | UBP6 | 19 | 2.87% |
| 18 | Campylobacterota | Unknown | 16 | 2.42% |
| 19 | Iainarchaeota | JAGOBX01 | 15 | 2.27% |
| 20 | Muiribacteriota | Patescibacteriota | 14 | 2.11% |
| 21 | JAGOBX01 | Nanobdellota | 13 | 1.96% |
| 22 | Bacteroidota | Muiribacteriota | 13 | 1.96% |
| 23 | DYJV01 | JAGOBX01 | 10 | 1.51% |
| 24 | Bacteroidota | Patescibacteriota | 10 | 1.51% |
| 25 | Acidobacteriota | Iainarchaeota | 10 | 1.51% |

**b**

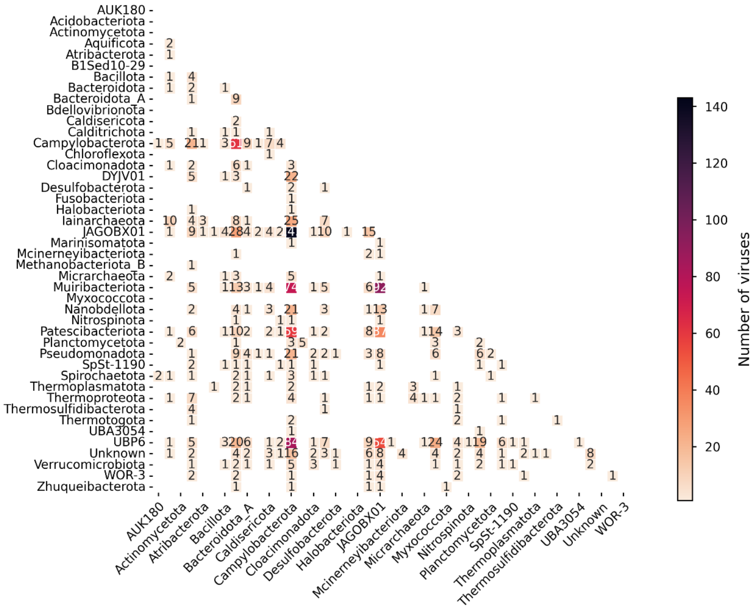



**Supplementary Figure 5 | Quantifying cross-phylum infections. A)** Table of most abundant cross-infected pairs. Columns show the taxonomic identity of the microbial hosts involved in cross-phylum infections, the number of viruses infecting those microbial phylum pairs, and the percent of cross-phylum generalist viruses infecting those taxonomic pairs. **B)** Heatmap of all cross-infected phyla with zeros masked.

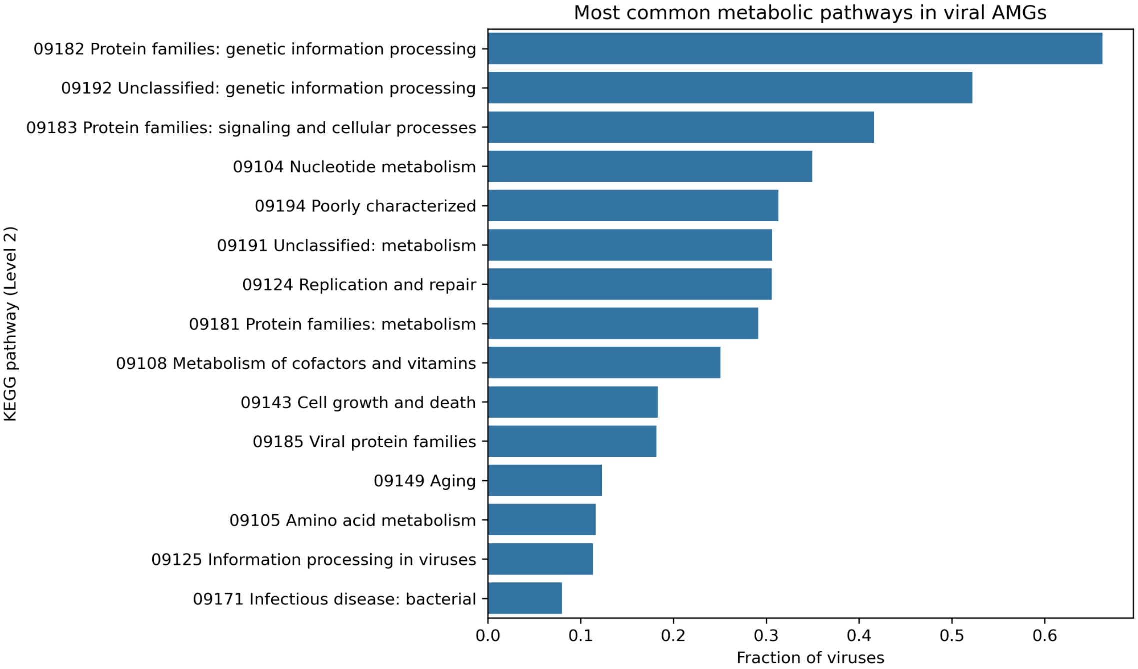


**Supplementary Figure 6 | Most common metabolic pathways in viral AMGs.**

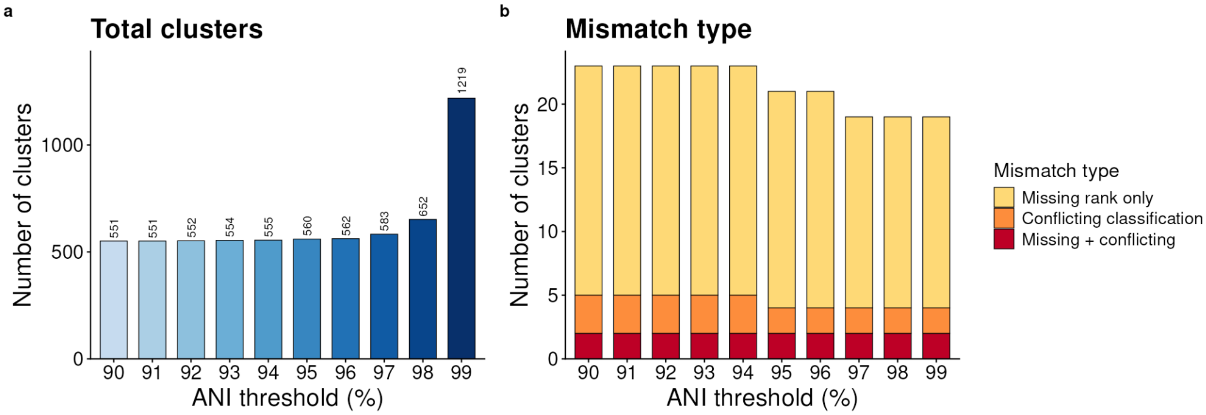


**Supplementary Figure 7 | A 96% ANI threshold balances MAG dereplicated while maintaining minimal dereplication of MAGs with conflicting taxonomic classifications. a)** Count of MAG clusters created through dereplication at increasing ANI thresholds 90-99%. **b)** Count of MAGs clustered together with a mismatch or conflict in taxonomic classification at ANI thresholds 90-99%.
